# Self in Apathy: Loss of Agency Reduces Effort-Based Motivation by Lowering the Value of Actions

**DOI:** 10.64898/2026.12.22.774241

**Authors:** Yannick Mijsters, Juan Carlos Farah, Levi Goldberg, Franco Miguel Valencia, Halima Rafi, Caroline Rouge, Simona Losacco, Michele Di Ponzio, Pierre Vassiliadis, Friedhelm Hummel, Jevita Potheegadoo, Fosco Bernasconi, Olaf Blanke

**Affiliations:** Laboratory of Cognitive Neuroscience, Neuro-X Institute, Faculty of Life Sciences, École Polytechnique Fédérale de Lausanne (EPFL), Geneva, Switzerland; Defitech Chair of Clinical Neuroengineering, Neuro-X Institute, École Polytechnique Fédérale de Lausanne (EPFL), Geneva, Switzerland; Defitech Chair of Clinical Neuroengineering, Neuro-X Institute, EPFL Valais, Sion, Switzerland; Max Planck University College London Centre for Computational Psychiatry and Ageing Research, University College London, London WC1B 5EH, UK; Department of Brain Sciences, Imperial College London, London W12 0NN, UK; Department of Clinical Neurosciences, Hôpitaux Universitaires de Genève (HUG), Geneva, Switzerland

**Keywords:** Sense of agency, Apathy, Effort-based decision-making, Computational modeling, Visuomotor conflict

## Abstract

Apathy, a reduction in self-generated goal-directed behavior, involves reduced willingness to exert effort for reward and spontaneously fluctuates as a state. Effort-based decision-making (EBDM) research has modeled choice as effort-reward trade-offs, but has not integrated sense of agency, a key component of self-generated behavior, into apathy models.

In a preregistered study with 81 healthy participants, we tested whether disrupting agency by introducing visuomotor conflict into an EBDM task induces apathy. Conflict reduced agency and willingness to exert effort, and increased state apathy, with agency loss and state apathy serially mediating the effect on choice. Modeling showed conflict imposed a direct cost on offer value, consistent with value-based models of apathy, without reducing choice precision, and slowed evidence accumulation, a signature of clinical apathy. These findings integrate self-related processes into computational apathy models and show that agency loss induces a reversible apathy-like state, advancing understanding of motivation in health and disease.

## 1 Introduction

Apathy refers to diminished motivation, characterized by a reduction in self-generated goal-directed behaviors (Levy & Dubois, 2006; Marin, 1991). It is a transdiagnostic symptom, commonly observed across neurological and psychiatric disorders, including Parkinson’s disease (PD) (Pagonabarraga et al., 2015), Alzheimer’s disease (Lanctôt et al., 2017), stroke (Mayo et al., 2009), depression (Treadway & Zald, 2011), and schizophrenia (Foussias & Remington, 2010). It has been shown to severely affect patients’ quality of life, reduce functional independence and worsen disease prognosis (Lanctôt et al., 2017), and it increases the societal costs of care, most of which fall on family caregivers (Kruse et al., 2023). Apathy is not confined to medical conditions: it also varies along a continuum in the healthy population, where subclinical levels carry significant personal costs, such as feelings of loneliness and meaninglessness, poorer general health, and lower life satisfaction (Vansteenkiste et al., 2004), as well as cognitive and functional decline (Clarke et al., 2010).

Apathy consists of executive, emotional, and self-initiation dimensions (Levy & Dubois, 2006; Pagonabarraga et al., 2015), and is assessed using standardized clinical scales that capture this multidimensionality (Radakovic & Abrahams, 2014; Sockeel et al., 2006; Starkstein et al., 1992). Seminal work has shown that, beyond clinical scales, apathy can be studied behaviorally and computationally as an altered cost–benefit evaluation, with greater sensitivity to effort and reduced responsiveness to reward (e.g., Husain & Roiser, 2018; Pessiglione et al., 2018). Effort-based decision-making (EBDM) tasks quantify this trade-off by having participants accept or reject offers that pair an effort level with a reward. In healthy participants, EBDM studies have shown that more apathetic individuals are less willing to exert effort for a given reward (Bonnelle et al., 2015; Derosiere et al., 2025). Computational models of these choices have linked apathy to reduced reward sensitivity (Le Heron, Manohar, et al., 2018) and—using hierarchical drift diffusion models—to slower evidence accumulation (Saleh et al., 2021). Continuous monitoring of effort-based choices and subjective ratings has also shown that motivation is not constant, but rather fluctuates from day to day, with these momentary motivational states interacting with trait apathy (Hewitt et al., 2025). Nevertheless, the mechanisms that drive these fluctuations are not fully understood, and whether apathy itself can shift on the much shorter timescale of minutes has, to our knowledge, not been tested. We therefore distinguish trait apathy, a person’s general level of apathy over weeks, from state apathy, its moment-to-moment level, which we measured with items adapted from a trait apathy scale (Radakovic & Abrahams, 2014).

Research linking apathy to EBDM has examined what makes an action costly or rewarding, such as the effort required, the reward offered, or accumulating fatigue (Le Heron et al., 2019; Matthews et al., 2023), but not the self that performs the action. Yet the self is central to apathy: in its self-initiation dimension, patients struggle to generate actions spontaneously while remaining able to perform them on command (Levy, 2012; Levy & Dubois, 2006; Marin, 1991). A key self-monitoring process through which actions are experienced as one’s own is the sense of agency (hereafter referred to as “agency”), the perceived control over one’s actions and, through them, their outcomes in the world (Farrer et al., 2008; Frith et al., 2000; Haggard, 2017; Jeannerod, 1999; Kannape & Blanke, 2012; Wen, 2019). Agency is thus closely tied to the experience of one’s actions as self-generated (Haggard et al., 2002), the capacity that is impaired in self-initiation apathy (Levy & Dubois, 2006; Pagonabarraga et al., 2015). Changes in agency have been induced experimentally by exposing participants to sensorimotor mismatch (Farrer et al., 2008; Sato & Yasuda, 2005), by contrasting actively performed with passively observed actions (Haggard et al., 2002), or by telling participants which action to perform rather than letting them choose (Chambon et al., 2014; Giersiepen et al., 2024). The latter distinction, between chosen and instructed action, mirrors the clinical picture of self-initiation apathy described above. These observations suggest overlapping mechanisms between apathy and agency, further supported by shared neural substrates—for example, in supplementary and pre-supplementary motor areas—which contribute to the initiation of voluntary action, apathy (Bonnelle et al., 2016; Le Heron et al., 2019), and agency (Seghezzi et al., 2021).

Given these findings and based on prior untested proposals that agency relates to motivation (Burger & Cooper, 1979; de Charms, 1968; Eitam et al., 2013; Leotti et al., 2010), we hypothesized in a preregistered study (Mijsters et al., 2025) that disrupting agency would reduce participants’ incentive to initiate effortful actions in EBDM, even when rewards are objectively valuable. Computationally, under value-based accounts of apathy (Husain & Roiser, 2018; Le Heron, Manohar, et al., 2018), losing control over an action’s outcome may make that action less worth performing, so that agency loss enters cost–benefit computations as an additional cost alongside effort, as has been shown for fatigue (Matthews et al., 2023; Müller et al., 2021). Alternatively, building on cue-integration accounts in which agency is inferred from cues weighted by their reliability (Moore & Fletcher, 2012; Wen & Imamizu, 2022), uncertainty about whether one’s actions produce their outcomes could carry over into decisions in EBDM, making the evaluation of offers less reliable and reducing the precision with which their values are compared without shifting the values themselves.

In this study, we tested, in healthy participants, whether disrupting agency is sufficient to induce apathy-like behavior and experience, hypothesizing that a loss of agency would reduce motivated behavior and increase subjective apathy. Furthermore, we used computational modeling to explore whether potential agency effects on choice reflect an additional cost on offer value or a reduction in choice precision. To test these hypotheses, we developed a novel agency-EBDM task, building on established paradigms in which participants make accept/reject decisions about effort-reward combinations (e.g., Bonnelle et al., 2015) and where accepted trials require repeated key tapping (Treadway et al., 2009; see Fig. 1). Crucially, we integrated a within-subject visuomotor conflict manipulation known to modulate agency (Farrer et al., 2013; Sato & Yasuda, 2005), varying the temporal congruency between participants’ motor actions and their visual feedback (i.e., a bar rising with each tap) across experimental blocks. In the condition without visuomotor conflict, visual feedback was immediate, supporting intact agency; in the condition with visuomotor conflict, feedback was delayed by a random interval, disrupting the perceived link between action and outcome. To summarize, the present study examined the relationship between agency and apathy in four ways: (1) behaviorally, as quantified by acceptance rates in the EBDM task; (2) subjectively, as indexed by state apathy ratings; (3) computationally, using choice models to compare the value- and precision-based accounts and drift diffusion models to characterize evidence accumulation; and (4) at the level of individual differences, as indicated by trait apathy measured with standardized scales.

**Fig. 1.**
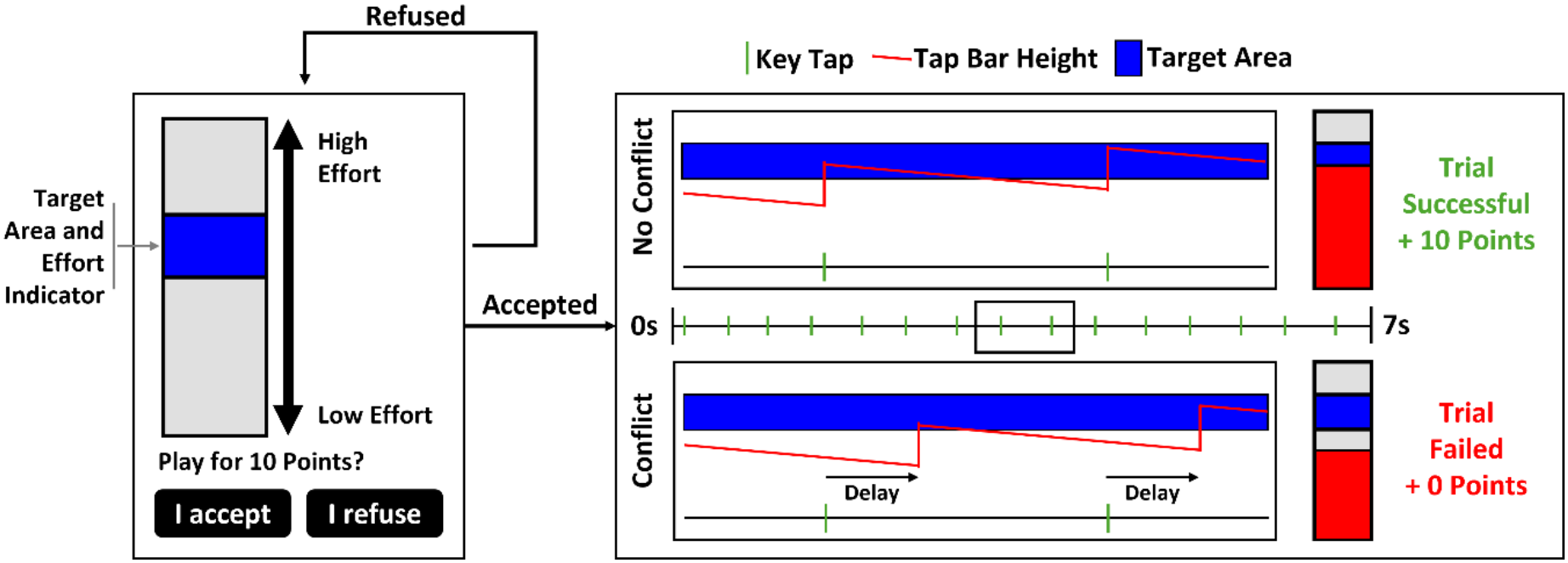
Participants received offers to accept or decline a key tapping task at varying levels of effort and reward. Participants performed the task on 50% of accepted offers, with the goal of keeping a red bar inside a blue target area. The bar rose with each key tap and decayed continuously. In the conflict condition, the relationship between the key taps and the visual feedback of the red bar was disrupted using a temporal delay.

## 2 Results

### Visuomotor Conflict Reduces both Subjective Agency and Motivated Behavior

To confirm the effectiveness of the agency manipulation, we compared the subjective agency ratings, collected at the beginning of each block, between blocks with and without visuomotor conflict. As predicted, participants reported significantly lower agency in blocks with visuomotor conflict (no conflict: 4.84 ± 0.70, conflict: 2.95 ± 1.54; difference: 1.89 ± 1.75; W = 81.0, p < 0.001, dz = 1.08; Fig. 2A).

**Fig. 2.**
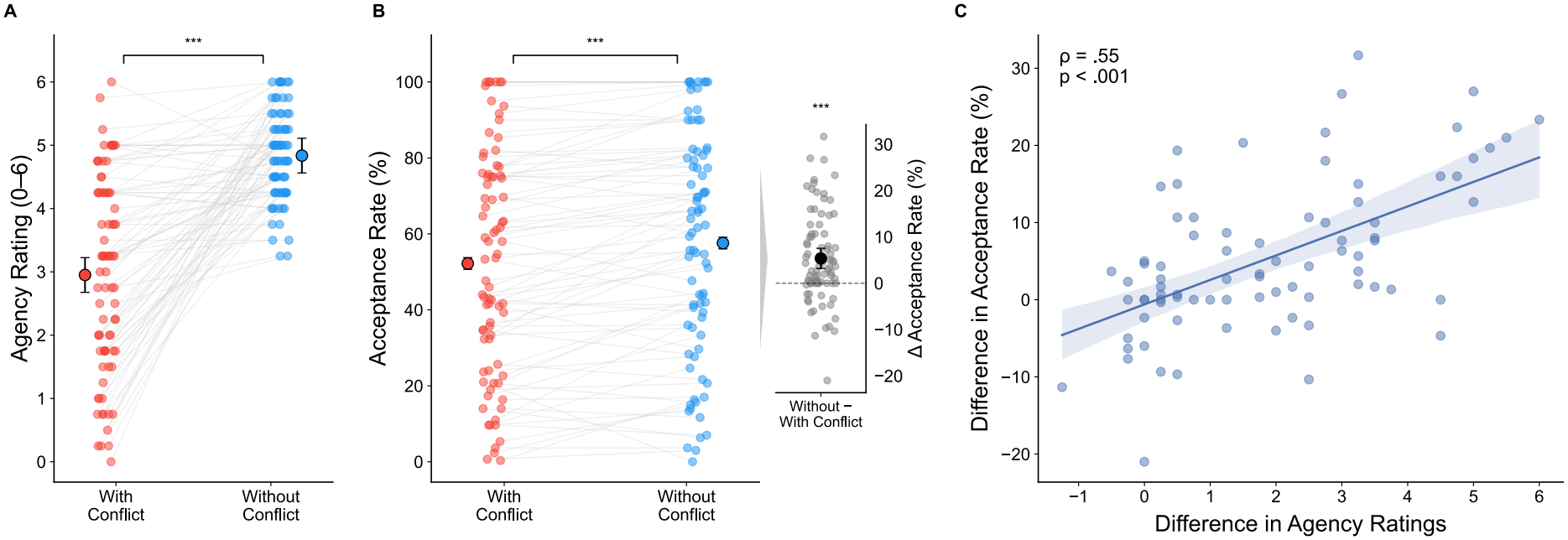
**A)** Subjective agency ratings were lower in blocks with visuomotor conflict compared to blocks without. **B)** Acceptance rates were similarly reduced under conflict. The right panel shows the distribution of individual difference scores (without conflict minus with conflict). **C)** Individual differences in agency loss were associated with individual differences in acceptance rate reduction. Difference scores reflect without conflict minus with conflict for both axes.

Concerning the EBDM task, we analyzed the effect of the visuomotor conflict on the participants’ motivation to engage in the task. As predicted (preregistered hypothesis 1), participants showed an overall decrease in acceptance rates in blocks with conflict compared to blocks without conflict (no conflict: 57.6 ± 29.3%, conflict: 52.2 ± 29.6%; difference: 5.4 ± 9.8%; dz = 0.55; Fig. 2B), confirmed by a significant main effect of conflict in a generalized linear mixed model (GLMM; β = −0.87, z = −5.10, p < 0.001; Supplementary Tables S2–S3). The reported model extends the preregistered random-intercept model with by-participant random slopes and a block covariate; the effect was robust both to this choice and to excluding near-deterministic responders (Supplementary Table S4).

Next, we examined the relationship between subjective agency and the reduction in motivated behavior. We calculated the difference in agency ratings and acceptance rates between blocks with and without conflict and found a significant positive correlation between the difference in agency scores and the difference in acceptance rates (ρ = 0.55, p < 0.001; Fig. 2C). Thus, participants who experienced greater loss of agency showed larger reductions in acceptance rates, suggesting that the motivational consequences of visuomotor conflict were closely linked to its subjective impact on agency. This link was not explained by task difficulty. Visuomotor conflict also made the task harder, both subjectively (higher difficulty ratings) and objectively (fewer successfully completed trials). However, when agency, rated difficulty and task success were tested together as parallel mediators of the conflict effect, agency still predicted acceptance with difficulty and success held constant (β = 1.74, p = 0.012), whereas difficulty did not predict acceptance once agency was taken into account (β = −0.45, p = 0.50). Task success also predicted acceptance (β = 14.90, p = 0.005), but only the indirect effect through agency reached significance (−3.43 percentage points, 95% CI [−7.25, −0.07]; task success: −1.98 [−4.05, 0.18]; difficulty: −0.64 [−3.49, 2.18]; Supplementary Section 2; Supplementary Fig. S1).

As expected (preregistered hypothesis 2), acceptance rates varied with both effort and reward, increasing with lower effort and with higher reward (linear effort: β = −1.55, z = −6.30, p < 0.001; linear reward: β = 6.03, z = 10.97, p < 0.001; Fig. 3A). Investigating whether the conflict effect on acceptance depended on offer value, we found that the linear conflict × effort term was at the threshold of significance (β = −0.15, z = −1.96, p = 0.050; Fig. 3B) and the linear conflict × reward term was significant (β = −0.23, z = −2.49, p = 0.013; Fig. 3C). However, the omnibus tests of both interactions were not significant (conflict × effort: χ²(4) = 4.52, p = 0.341; conflict × reward: χ²(4) = 9.45, p = 0.051), nor was the conflict × effort × reward interaction (Type III Wald χ²(16) = 7.36, p = 0.97; Supplementary Table S3), and both two-way terms depended on the random-effects structure (Supplementary Table S4).

**Fig. 3.**
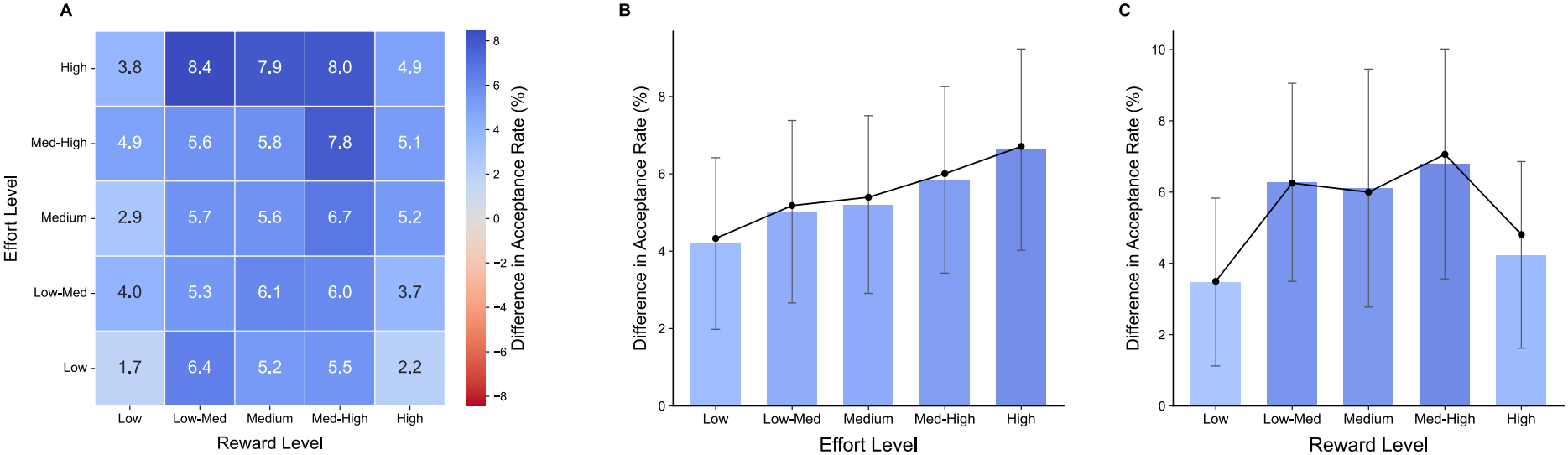
**A)** Heatmap showing the difference in acceptance rates between blocks without and with visuomotor conflict across all effort–reward combinations. **B)** Conflict effect on acceptance at each effort level: behavioral differences (bars) and population-averaged predictions from the GLMM (black line). The conflict effect was present at all effort levels. **C)** Conflict effect on acceptance at each reward level: behavioral differences (bars) and population-averaged predictions from the GLMM (black line). Error bars: 95% CI. Difference scores reflect without conflict minus with conflict throughout.

### Trait Apathy Is Linked to Acceptance and Visuomotor Conflict Sensitivity

Next, we examined whether trait apathy, as measured by the Dimensional Apathy Scale (DAS; Radakovic & Abrahams, 2014), was reflected in overall motivated behavior during the task (n = 77). DAS scores (22.0 ± 9.2) spanned the typical to clinical range of trait apathy (including four participants at clinical apathy levels). Consistent with previous findings linking trait apathy to EBDM (Bonnelle et al., 2015; Le Heron, Plant, et al., 2018), we observed that higher trait apathy was associated with lower acceptance rates (ρ = −0.24, 95% CI [−0.45, −0.02], p = 0.033; Fig. 4A).

**Fig. 4.**
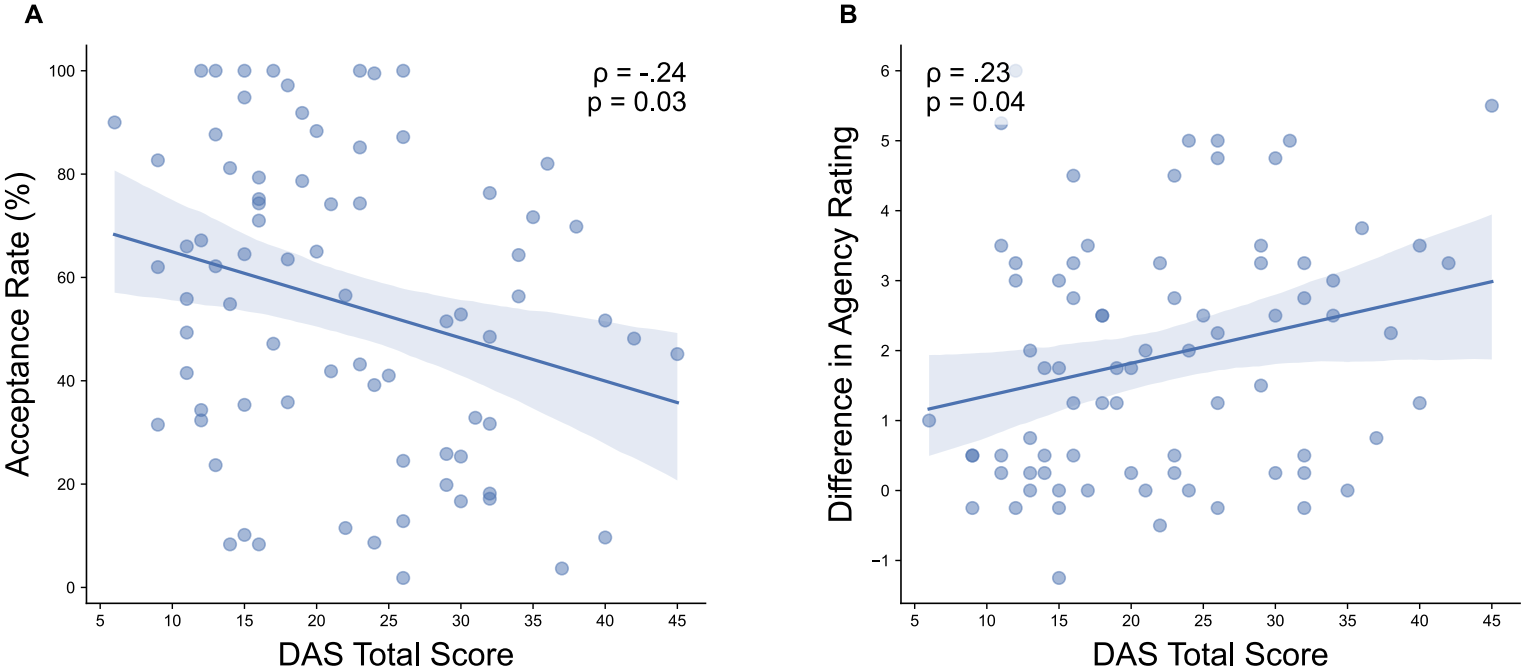
**A)** Higher DAS total scores were associated with lower overall acceptance rates. **B)** Higher DAS total scores were associated with greater reductions in agency ratings in blocks with conflict compared to blocks without visuomotor conflict. Difference scores reflect without conflict minus with conflict.

We extend those findings by showing that higher trait apathy was also associated with greater loss of agency (ρ = 0.23, p = 0.04; Fig. 4B). A block-level mixed model showed that this reflected sensitivity to conflict rather than baseline differences: trait apathy was unrelated to agency without conflict (β = 0.01, SE = 0.08, p = 0.93) but was associated with a larger reduction under conflict (conflict × trait apathy: β = −0.43, SE = 0.19, p = 0.031). It was not associated with a larger conflict-induced drop in acceptance (ρ = 0.16, p = 0.18).

### State Apathy Increases with Visuomotor Conflict and Is Correlated with Reduced Acceptance Rates and Sense of Agency

Next, we analyzed whether visuomotor conflict not only modulated the objective measure of motivation (i.e., acceptance rates), but also the level of subjective apathy at a particular point in time (referred to as *state apathy)*. State apathy was gauged at the end of every block using a six-item questionnaire adapted from the DAS (see Methods). Blocks with visuomotor conflict elicited higher state apathy than blocks without (no conflict: 2.27 ± 0.92, conflict: 2.49 ± 0.86; dz = 0.46; Fig. 5A). Note that state apathy is the mean of six items on a 0–6 scale (see Methods), so these values are not comparable to DAS total scores (range 0–72). This effect was confirmed in a linear mixed model with a significant main effect of conflict (β = 0.22, t = 4.94, p < 0.001). State apathy also rose across blocks (β = 0.09, t = 9.20, p < 0.001), but because block order was randomized within halves, this drift was independent of conflict (r = 0.004), and the conflict effect remained stable throughout the session (conflict × block: β = −0.01, p = 0.58; Fig. 5B). The conflict effect on state apathy was the largest of five block-end ratings (Supplementary Table S6). Conflict also lowered self-rated motivation (β = −0.17, p = 0.010), but not attention (β = −0.08, p = 0.17) or left-arm fatigue (β = 0.09, p = 0.21); its effect on overall tiredness approached significance (β = 0.14, p = 0.051). Average state apathy was reliable and correlated with trait apathy (ρ = 0.28, p = 0.015, n = 77; reliability in Supplementary Section 4). Visuomotor conflict thus increased not only behavioral but also subjective apathy.

**Fig. 5.**
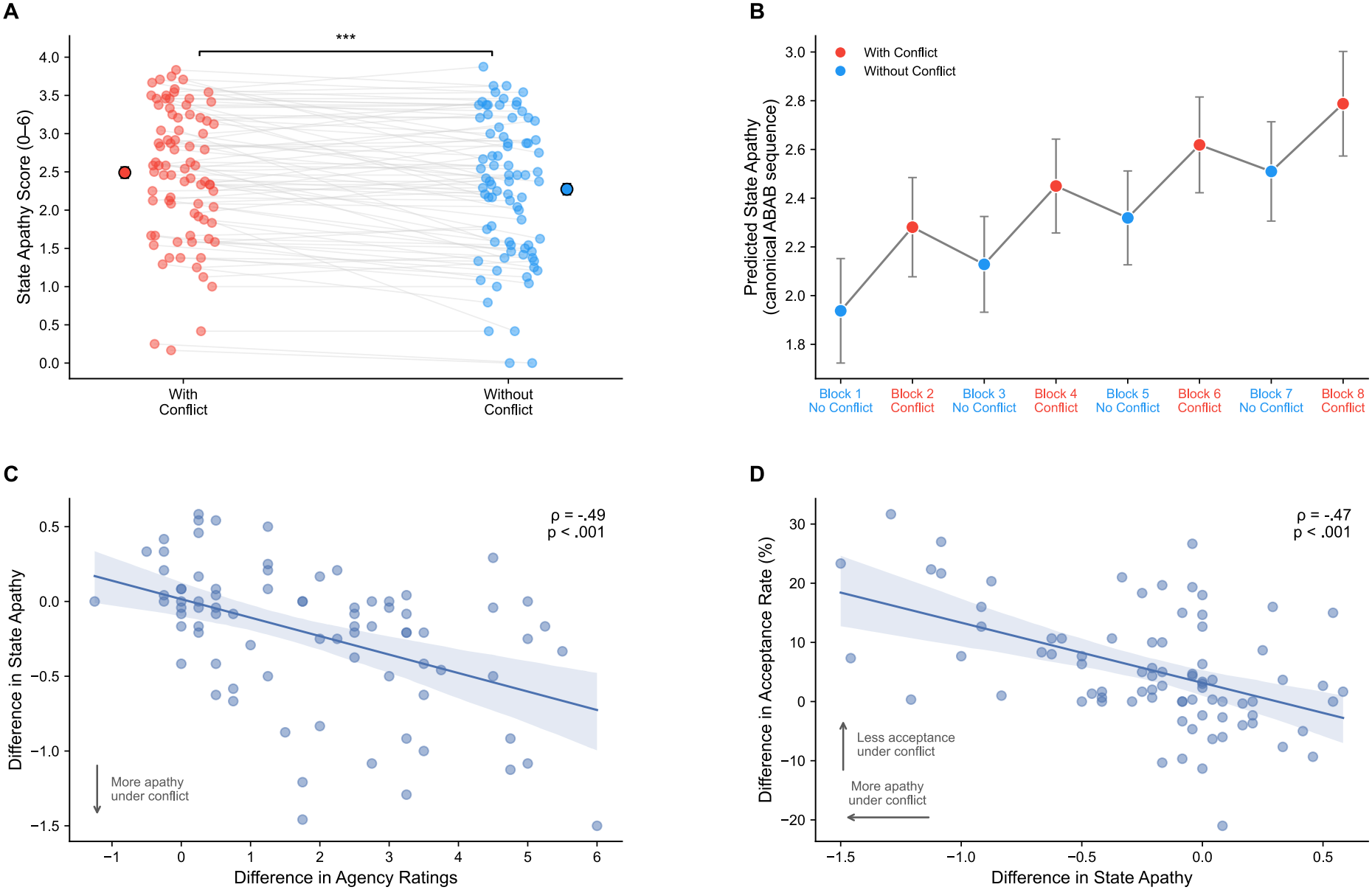
**A)** State apathy ratings were higher in blocks with visuomotor conflict compared to blocks without conflict, with model predictions for an idealized alternating sequence **(B)** showing state apathy rising and falling in step with the conflict condition throughout the session (error bars: 95% CI). **C)** Greater agency loss under conflict was associated with larger conflict-induced increases in state apathy. **D)** At the between-subject level, larger conflict-induced increases in state apathy were associated with larger reductions in acceptance rates. Difference scores reflect without conflict minus with conflict.

We then asked whether this subjective effect was linked to the agency manipulation and to behavior. Participants who lost more agency under conflict showed larger increases in state apathy (ρ = −0.49, p < 0.001; Fig. 5C). Likewise, those with larger increases in state apathy also showed larger conflict-induced reductions in acceptance (ρ = −0.47, p < 0.001; Fig. 5D), indicating that this subjective shift was reflected in choice behavior. Visuomotor conflict thus produced a consistent pattern across three measures (lower agency, higher state apathy, and lower acceptance), and the size of these changes covaried across individuals.

Based on these data, we conducted a multilevel mediation analysis with visuomotor conflict as the predictor, agency ratings and state apathy as sequential mediators, and acceptance rate as the outcome (Fig. 6; Supplementary Table S9). Visuomotor conflict reduced agency (path a₁: β = −1.89, t = −17.4, p < 0.001), reduced agency in turn was associated with increased state apathy (path d₂₁: β = −0.083, t = −4.62, p < 0.001), and higher state apathy was associated with lower acceptance (path b₂: β = −11.86, t = −9.93, p < 0.001). The indirect effect through this sequential pathway was significant (−1.86 percentage points, 95% CI [−3.04, −0.93]), accounting for approximately 35% of the total effect of conflict on acceptance (95% CI [17%, 63%]). A comparable share ran through agency alone, but its confidence interval included zero (−1.98, [−4.13, 0.16]). The indirect effects together accounted for 85% of the total effect (−5.35 percentage points), and the direct effect was not significant (path c′: β = −0.78, t = −0.45, p = 0.66). Visuomotor conflict thus reduced motivated behavior largely through reduced agency, in part via a sequential pathway in which reduced agency increased state apathy, which in turn lowered acceptance.

**Fig. 6.**
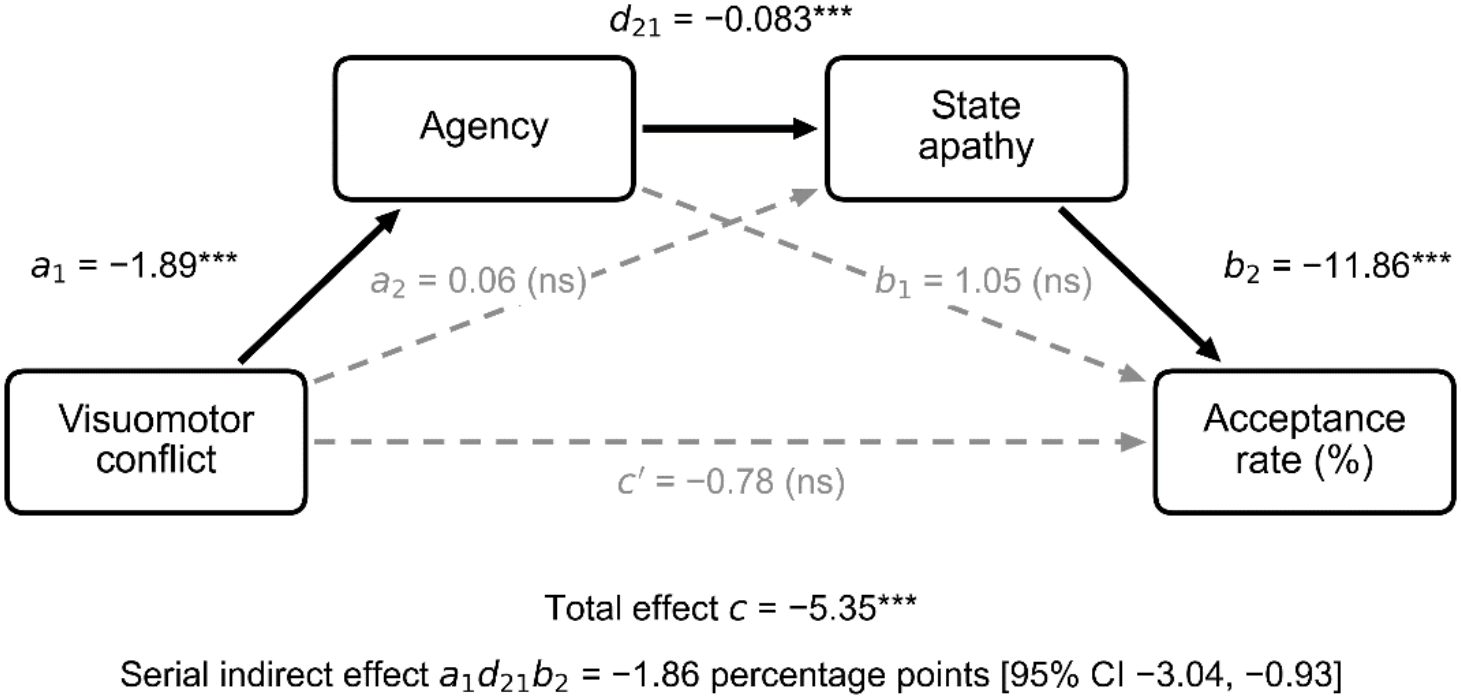
Serial mediation analysis showing the sequential pathway from visuomotor conflict to acceptance rates through agency loss and increased state apathy. Solid arrows indicate significant paths; dashed arrows indicate non-significant paths. ***p < 0.001.

### Computational Modeling: Conflict Imposes Fixed Cost on Subjective Value of EBDM Offers and Decreases Evidence Accumulation toward Accepting

Here, we used two complementary views of the same decision. We used (1) choice models, fit to choices alone, to characterize how conflict enters the subjective value of offers, and (2) hierarchical drift diffusion models (HDDM), fit to choices and response times together, to characterize how it alters evidence accumulation, response caution and initial bias.

### Conflict Imposes a Fixed Cost on Subjective Value (Choice Modeling)

We tested two competing accounts using choice models fit to trial-level decisions. Under a value-based account, conflict directly reduces the subjective value of effortful action, entering the value function as an extra cost (e.g., subjective value = reward − effort − conflict). Under the alternative precision-based account, conflict reduces choice precision, that is, how consistently offer values guide choice, thereby increasing randomness in choices. This was operationalized as conflict scaling how strongly each offer’s net value (reward minus effort) drove choice, without shifting it (Supplementary Table S10). These models require variability in choices, so seven participants who accepted or rejected at least 99% of offers were excluded.

Model comparison favored the value-based account. The additive conflict cost model provided better fit than the precision-modulation model according to the Bayesian information criterion (BIC; mean: 418.28 vs. 429.96; ΔBIC = 11.68; Fig. 7A; Supplementary Table S11), and had the lowest BIC for 47.3% of participants, compared to 9.5% for the precision model and 43.2% for a baseline model without conflict (protected exceedance probability, PXP: 0.80 vs. 0.00; baseline: 0.20). In direct pairwise comparison, it was preferred in 74.3% of participants. The parameter estimates showed the same dissociation directly: the conflict cost parameter was positive in 74.3% of participants (median = 0.47; W = 532, p < 0.001), whereas conflict had no systematic effect on decision precision (β_conflict: median = 0.03, negative in 45.9%; W = 1198, p = 0.31). Model recovery confirmed that the value- and precision-based models were rarely confused (6% and 1% of simulated datasets; Supplementary Table S12), but also showed limited sensitivity to small effects, so baseline wins likely indicate conflict effects too small to justify an additional parameter rather than their absence (under the Akaike information criterion, AIC, which penalizes additional parameters less, the cost model was best for 47 and the baseline model for 16 of 74 participants; Supplementary Section 6).

**Fig. 7.**
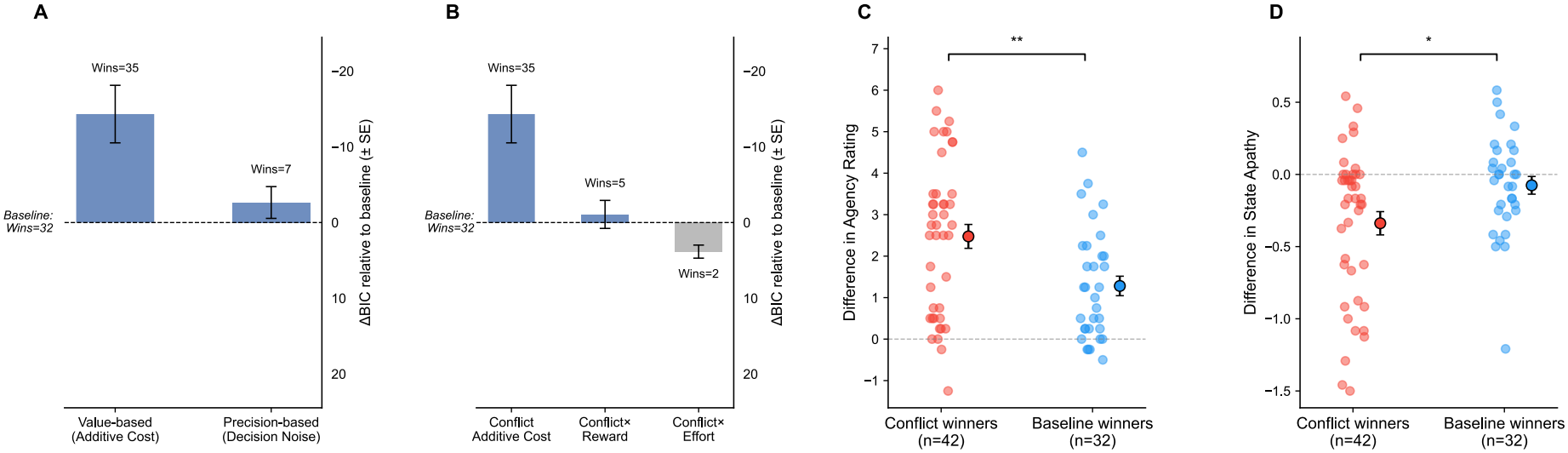
**A)** Mean ΔBIC relative to baseline for the value-based (additive cost) and precision-based (decision noise) models; bars extending upward indicate better fit than baseline, with participant win counts annotated. **B)** Extended model comparison across value-based model variants. **C)** Conflict model winners showed greater agency loss under visuomotor conflict compared to baseline model winners. **D)** Conflict model winners showed greater increases in state apathy under visuomotor conflict compared to baseline model winners. Difference scores reflect without minus with conflict.

Variants in which conflict interacted multiplicatively with effort or modulated reward sensitivity did not improve on the additive cost (best for 2 and 5 participants; PXP = 0.00 for both; Fig. 7B), although model recovery indicates limited sensitivity to such interactions (Supplementary Table S12). Across all models, based on BIC, 42 participants (56.8%) were best fit by a model incorporating conflict (conflict winners) and 32 (43.2%) by the baseline model (baseline winners). We asked whether this split in choice behavior was mirrored in participants’ subjective experience. Baseline winners reported significantly smaller reductions in agency under conflict compared to conflict winners (1.28 ± 1.33 vs. 2.48 ± 1.87; U = 937, p = 0.004, d = 0.72; Fig. 7C), although their agency loss was itself clearly above zero (W = 21.5, p < 0.001). Their state apathy, however, did not detectably increase (Δ = −0.08 ± 0.35; W = 168.5, p = 0.29), whereas conflict winners showed a clear increase in state apathy (−0.34 ± 0.52; W = 126.5, p < 0.001; group difference: U = 474.5, p = 0.032, d = 0.58; Fig. 7D). The groups did not differ in trait apathy (conflict winners: 23.4 ± 9.7, n = 39; baseline winners: 21.0 ± 9.2, n = 31; U = 684, p = 0.35, d = 0.25). Given the recovery results, these groups may reflect the size of the behavioral conflict effect rather than qualitatively distinct responders.

At the group level, visuomotor conflict thus altered motivated behavior through a value-based mechanism, reducing the subjective value of effortful action, rather than choice precision. Participants whose choices were sensitive to conflict also showed greater agency loss and state apathy increases, consistent with shared agency-apathy processes.

### Drift Diffusion Modeling Reveals Reduced Evidence Accumulation under Conflict

While the choice models characterize how visuomotor conflict alters valuation, they do not capture how decisions unfold over time. Conflict also changed response times: in a log-RT mixed model, rejections were faster under conflict (−62 ms, 95% CI [−91, −33]; −7.8%; p < 0.001), whereas acceptances were not (+4 ms [−20, 29]; p = 0.74; conflict × choice: F(1, 69.9) = 15.13, p < 0.001; Supplementary Section 7). To understand how conflict changed the decision process, we fit HDDM to combined choice and response time data from all 81 participants (excluding trials with response times outside 0.15–5 s, 8.4%, mostly fast rejections; Supplementary Section 7). The model decomposes decisions into drift rate (rate of evidence accumulation toward accepting), boundary separation (response caution), starting point (initial bias toward accept/reject) and non-decision time (sensorimotor processing); the latter was not regressed on conflict.

We compared nine models in which reward, effort, conflict, and targeted interactions influenced these parameters (Supplementary Table S13). In the reported model (M7), conflict modulated drift rate (including its interactions with effort and reward), boundary separation and starting point. M7 had the lowest deviance information criterion (DIC) among models in which only conflict, which was known before each offer, could shift the starting point. Two models that also let effort and reward shift the starting point (M8 and M9) had lower DIC, but produced uninterpretable trade-offs between starting point and drift, and yielded the same conflict effects (Supplementary Table S14). Conflict primarily affected evidence accumulation: it reduced drift rate (posterior mean difference = −0.21; 95% highest density interval (HDI) [−0.39, −0.05]; Fig. 8A), while the HDIs for conflict’s effect on boundary separation (−0.04, [−0.09, 0.01]) and starting-point bias (−0.014, [−0.031, 0.002]) included zero, as did those for the conflict × effort (−0.031, [−0.064, 0.002]) and conflict × reward interactions on drift rate (0.036, [−0.020, 0.097]; Supplementary Table S15). Conflict thus lowered the drift rate without shifting the starting point, indicating that it weakened the evidence for accepting each offer rather than inducing a block-level bias to reject. Posterior predictive checks showed that the model reproduced acceptance closely (observed vs. predicted: 0.607 vs. 0.608 without conflict, 0.552 vs. 0.556 with conflict; Supplementary Fig. S3).

**Fig. 8.**
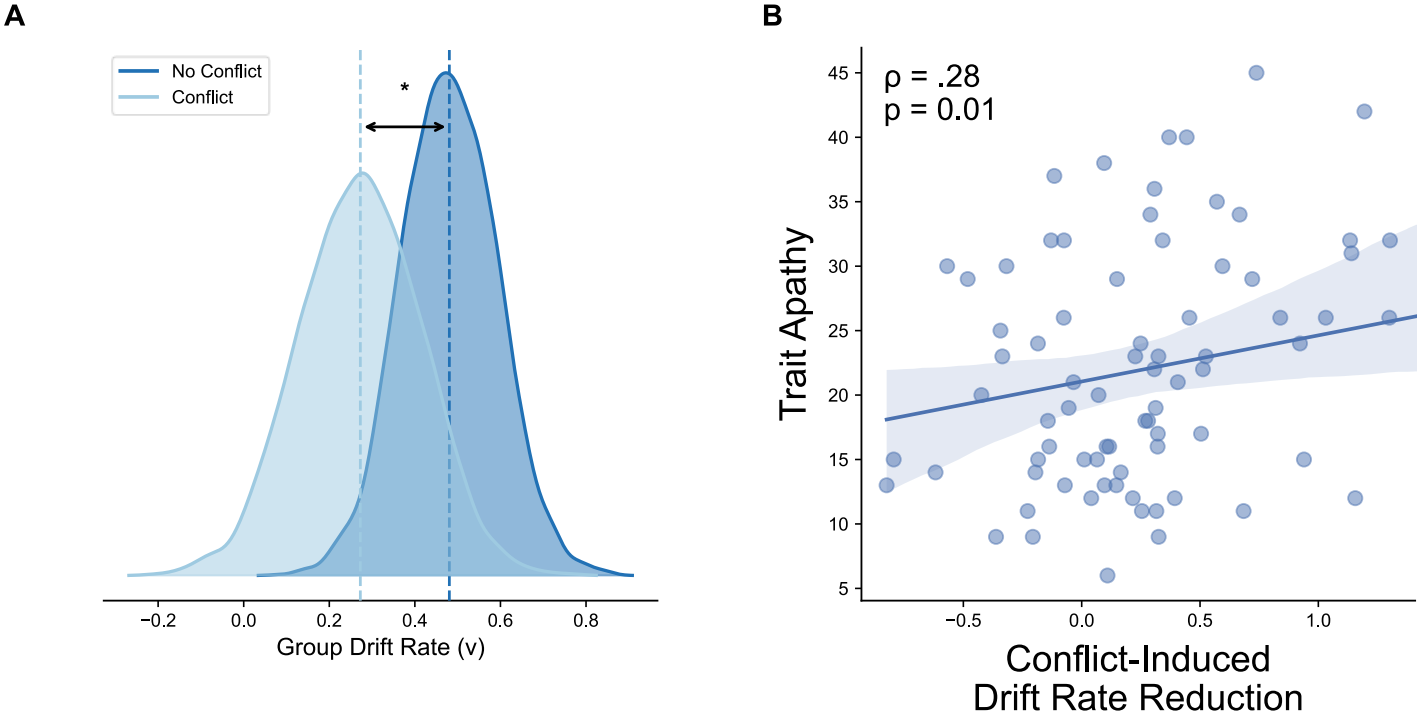
**A)** Posterior distribution of the group drift rate under conflict (light blue) and no-conflict (dark blue) conditions. Conflict credibly reduced drift rate, indicating that evidence accumulation was slowed under conflict. * 95% HDI excludes zero. **B)** Drift rate reductions correlated with higher trait apathy scores. Difference scores reflect without minus with conflict. *Two participants with extreme drift rate estimates (|v| > 2.9) were excluded from panel B for display clarity; all statistics were computed on the full sample*.

Conflict-induced reductions in drift rate correlated with agency loss (ρ = 0.42, p < 0.001) and with increases in state apathy (ρ = −0.28, p = 0.01; negative because increases yield negative difference scores), mirroring the behavioral effects, as expected given that the drift change closely tracked the drop in acceptance (ρ = 0.73). For trait apathy, the drift rate added information beyond choices: higher trait apathy was associated with a larger reduction in drift rate (ρ = 0.28, p = 0.01; Fig. 8B), also when controlling for the drop in acceptance (partial ρ = 0.24, p = 0.03), whereas it was not associated with the drop in acceptance itself (ρ = 0.16, p = 0.18). Together with the choice models, these results indicate that conflict acted on the decision process itself, slowing evidence accumulation toward accepting rather than altering response caution or initial bias, largely independently of the effort and reward on offer, in line with the additive cost identified above.

## 3 Discussion

In this preregistered study conducted with 81 healthy participants, we investigated whether changes in agency modulate apathy and how this is accounted for by computational apathy models. Using a new agency-apathy task that integrated an established EBDM paradigm with a visuomotor agency paradigm, we report five main findings. (1) Visuomotor conflict, which reliably lowered subjective agency reports, decreased EBDM acceptance rates, a behavioral marker associated with apathy (Figs. 2 and 3). (2) Participants also reported an increase in their subjective apathy ratings after blocks with visuomotor conflict (Fig. 5), and the effect of visuomotor conflict on acceptance was mediated by the sequential pathway of decreased subjective agency and increased levels of state apathy (Fig. 6). Computational modeling revealed (3) that visuomotor conflict was integrated as a direct cost on the subjective value of the EBDM offers, rather than reducing choice precision (Fig. 7A), and (4) that visuomotor conflict reduced the rate of evidence accumulation during decision making (Fig. 8A). (5) Finally, trait apathy modulated sensitivity to visuomotor conflict: more apathetic individuals showed larger reductions in subjective agency (Fig. 4) and in the rate of evidence accumulation (Fig. 8B). By integrating self-related processes into computational accounts of apathy, these findings show that loss of agency induces fluctuations in state apathy, accompanied by a cost on offer value and slower evidence accumulation during decision making.

### Visuomotor Conflict Reduces Motivated Behavior

In line with previous agency research (Farrer et al., 2013; Sato & Yasuda, 2005), introducing a temporal mismatch between the motor action of key tapping and its visual feedback on the screen (i.e., the visuomotor conflict) reduced self-reported levels of agency in participants. Critically, as predicted, this visuomotor conflict also lowered acceptance rates in the EBDM task, while participants continued to trade effort against reward as in previous work (Chong et al., 2017; Klein-Flügge et al., 2015; Le Bouc et al., 2016). Acceptance rates in EBDM tasks have previously been modulated by changing the state of the decision-maker, for example through dopamine withdrawal (Le Heron, Plant, et al., 2018) or accumulated fatigue (Matthews et al., 2023; Müller et al., 2021). Here, we manipulated a property of the action itself, the correspondence between an action and its outcome, and alternated it from block to block within a single session. That this alone reduced acceptance rates suggests that the willingness to exert effort depends not only on what an action costs and yields, but also on processes of self-monitoring and agency.

Self-generated action is a critical and common component of apathy (Levy, 2012; Levy & Dubois, 2006; Marin, 1991) and agency (Haggard et al., 2002), and when altered, as in self-initiation apathy, both goal-directed behavior and the agency that accompanies it may be diminished. The present data suggest that agency also influences apathy in its own right: when the outcomes of one’s actions feel less self-caused, motivation for further action decreases. Previous work has shown that action–effect contingency, a key determinant of agency, can bias simple action selection and response speed (Eitam et al., 2013; Karsh & Eitam, 2015), but not whether it affects the decision to engage in effortful, goal-directed behavior. Our design allowed us to address this question directly. While the participants’ tapping remained self-generated throughout the experiment (they still chose whether and how to tap), the temporal correspondence between tapping and its visual outcome was disrupted in conflict trials.

This visuomotor conflict led to a decreased acceptance rate, showing that disrupting the action–outcome relation reduces the willingness to initiate effortful action. That this reduction scaled with each participant’s loss of agency (Fig. 2C)—and that only agency, but not rated difficulty or task success, carried a significant indirect effect (Supplementary Section 2)—further strengthens the proposed link between agency, motivated behavior and apathy. Two further factors deserve consideration. First, fatigue reduces the willingness to exert effort and accumulates over effortful work (Matthews et al., 2023; Müller et al., 2021). Although acceptance declined over the session (Supplementary Table S2), consistent with accumulating fatigue, conflict blocks were randomized within halves and spread evenly across the session (condition–position correlation: r = 0.004), so fatigue could not systematically differ between conditions. Moreover, the conflict effect on acceptance was unchanged when block-level tiredness and left-arm fatigue ratings were included as covariates (β = −0.85 vs. −0.86 without; Supplementary Section 3). Nor did the conflict effect grow as fatigue accumulated, as would be expected if conflict blocks were more fatiguing; instead, it modestly weakened (conflict × block: β = 0.04, p = 0.008; Supplementary Section 3). A related concern is that conflict may have lowered acceptance by making the outcomes of accepted offers more uncertain. However, task success, which indexes the probability of earning the reward, did not carry a significant indirect effect, and conflict did not reduce choice precision, as outcome uncertainty would predict (see computational results below), although such uncertainty is inherent to a loss of agency and cannot be fully separated from it. Second, conflict may also have raised the anticipated cost of control (Manohar et al., 2015): keeping the bar inside the target requires continuous, costly monitoring of tapping (Holroyd & Yeung, 2012; Shenhav et al., 2013), more so under conflict, where the delay makes each tap’s effect less predictable. This would place the effect also in the executive dimension of apathy, in which goal-directed behavior is reduced because planning and monitoring actions becomes difficult, making the control an action requires a limiting cost (Levy & Dubois, 2006). However, a cost of control should be reflected mainly in perceived difficulty and task success rather than in the sense of agency, yet agency remained associated with the reduction in acceptance when rated difficulty and task success were considered together (although these measures capture control demands only indirectly; Supplementary Section 2). Control demands may thus add to the effect but cannot account for the pathway through agency. The reduction in acceptance under visuomotor conflict is therefore unlikely to reflect fatigue or outcome uncertainty, and runs at least in part through agency, beyond any contribution of control demands.

### Visuomotor Conflict Increases Subjective Apathy

This reduced willingness to self-initiate effortful action was not only found behaviorally; participants also reported a subjective increase in their apathetic state (Fig. 5A). Previous work has tracked spontaneous day-to-day changes in motivation, a core component of apathy, by repeatedly sampling EBDM choices and subjective ratings (Hewitt et al., 2025). Our design induced comparable fluctuations in state apathy experimentally, and on a much shorter timescale, from block to block within minutes: state apathy rose and fell with the conflict condition across blocks (Fig. 5B).

Moreover, because state apathy was rated within the task, every report has a concurrent behavioral counterpart, and the two converged at two levels. First, blocks in which participants reported higher state apathy than their own average for that condition had fewer accepted offers (Supplementary Table S7). Second, across participants, those whose state apathy rose more under conflict also showed larger reductions in acceptance rates (Fig. 5D). Although these state changes were brief and would be only classified as fairly reliable (Shrout, 1998), average state apathy tracked trait apathy and responded more strongly to conflict than any other block-end rating (Supplementary Section 4; Supplementary Table S6). Conflict therefore did not merely shift choices, but, as we argue, induced an apathy-like state, expressed in both behavior and subjective experience.

State apathy changes were also linked to subjective agency. Participants who lost more agency under conflict showed larger increases in state apathy (Fig. 5C): the experiential effect of conflict, like the behavioral one, scaled with agency loss. A serial mediation analysis combined these links: the effect of conflict on acceptance was carried by a reduction first in agency followed by an increase in state apathy, with no significant remaining direct effect (Fig. 6). The pathway remained significant when the other block-end ratings (tiredness, left-arm fatigue, and attention) were included as covariates (Supplementary Section 4). We argue that this structure is in line with our self-monitoring and self-initiation account: a loss of agency induces an apathetic state, which in turn reduces the willingness to initiate action. Together with the behavioral effect, these findings provide experimental support for the long-standing proposal that experiencing agency is motivating (Burger & Cooper, 1979; de Charms, 1968; Eitam et al., 2013; Leotti et al., 2010). Agency was rated before the choices of each block and state apathy only at its end, and the order of the mediators was specified on theoretical grounds. These results are therefore consistent with, but do not establish, this pathway.

### Visuomotor Conflict Reduces the Value of Initiating Action, Mimicking the Computational Signature of Apathy

The computational results allowed us to distinguish whether the agency disruption influenced EBDM by impacting offer value or choice precision. In terms of our self-monitoring and self-initiation account, a loss of agency could influence decisions in two ways: through the loss of control itself, which is thought to be valued in its own right (Eitam et al., 2013; Leotti et al., 2010), or by carrying over as uncertainty that reduces the precision of choice. Building on choice models used by Derosiere et al. (2025) and Le Heron, Manohar, et al. (2018), we found support for the former: the loss of agency entered the decision as a cost on offer value, the same quantity through which apathy alters effort-based choice (Husain & Roiser, 2018; Le Heron, Manohar, et al., 2018). Participants differed in how strongly conflict affected their decisions, and this variation was mirrored in their loss of agency and increase in state apathy (Figs. 7C–D). The form of this cost also fits the self-initiation component: conflict acted as a general reduction in offer value (Fig. 7A), largely independent of the offer, as expected if disrupted agency reduces the value of initiating action as such. Two independent models converged on this interpretation: the choice models located the effect of conflict in offer value, and the drift diffusion model located it in the drift rate rather than the starting point (Fig. 8A). A shift in starting point would indicate a bias toward rejecting that is present before an offer is evaluated, whereas a lower drift rate indicates that, once evaluated, each offer provided weaker evidence that acting was worth it. For apathy, this suggests a reduced sense that action is worthwhile rather than a default preference for avoiding action (this separation rests on response times, which constrain drift rate and starting point differently, Supplementary Fig. S3).

Our drift diffusion results also link the conflict effect to clinical apathy. Clinical apathy is associated with a reduced baseline drift rate in EBDM drift diffusion models (Saleh et al., 2021). The dominant effect of our conflict manipulation had a similar form: a general slowing of evidence accumulation (Fig. 8A). Visuomotor conflict thus produced, in healthy participants, a pattern resembling one reported in clinical apathy. The signature of apathy may not be uniform across conditions: in Alzheimer’s and Parkinson’s disease, apathy has instead been linked to a bias toward rejecting offers and, in Parkinson’s disease, to an effort-dependent reduction in drift rate (Morris et al., 2026). Applying the present paradigm in clinical populations may thus help characterize these disease-specific signatures and inform the design of more targeted therapies.

### Trait Apathy Modulates Sensitivity to Visuomotor Conflict

Higher trait apathy was associated with lower acceptance rates in the EBDM task (Fig. 4A), corroborating previous data and the use of this task as a behavioral index of apathy (Bonnelle et al., 2015; Le Heron, Plant, et al., 2018). Participants with higher trait apathy also experienced larger reductions in agency under conflict (Fig. 4B), indicating greater sensitivity to agency disruption. This finding complements prior work that has linked apathy to action prediction, showing that more apathetic individuals hold less precise prior beliefs about achieving the intended outcome (Hezemans et al., 2020). Whereas Hezemans and colleagues related apathy to weaker prior expectations about action outcomes, our manipulation primarily disrupted sensorimotor feedback, against which such expectations are weighed when agency is inferred (Moore & Fletcher, 2012; Wen & Imamizu, 2022), although repeated conflict within blocks may also have shaped priors for subsequent actions. This precision of prior beliefs also differs from the choice precision tested in our choice models, which conflict left intact (Fig. 7A).

The link between trait apathy and greater sensitivity to agency disruption was further supported by the present computational data. In the drift diffusion model, the rate at which evidence accumulated toward a decision dropped more under conflict in more apathetic participants (Fig. 8B), even though their reduction in acceptance did not correlate significantly with trait apathy (ρ = 0.16, p = 0.18). We note that these associations were modest, but they connect the task to motivation outside the experiment: whereas acceptance, agency and state apathy were all measured under a visuomotor manipulation within the experiment, trait apathy reflects participants’ motivation more generally. Based on the finding that more apathetic individuals were more sensitive to agency disruption, both in their experience of agency and in how it changed their decision making, we posit that they may experience the small losses of agency common in daily life as more disruptive, and may therefore be less inclined to initiate further action.

### Limitations

Several limitations should be noted. First, temporal delay as a means of disrupting agency has known drawbacks, as a constant delay can be learned (Wen, 2019); we addressed this by resampling the delay on every tap during continuous action rather than delaying a single event. Moreover, higher-effort trials involved more taps and thus more exposure to conflict, confounding effort with dose and limiting the interpretation of conflict × effort interactions. Future work could equate exposure across effort levels and use other manipulations, such as spatial distortion, at several magnitudes. Second, the nature of the induced state is not fully resolved. Because conflict was both experienced during each block and anticipated for accepted offers, we cannot tell whether agency loss produces a general motivational state or devalues only the disrupted action. Measuring choices for an unaffected task after agency loss would distinguish these. We also did not measure affective states such as frustration, which could contribute alongside apathy. Third, generalization remains to be established. We tested a healthy online sample, and the findings should be compared with clinical populations in which apathy is prominent. The induced state should also appear on other markers of apathy, such as reduced response vigor, and above all as a reduction in self-initiated relative to externally cued action, which would provide the most direct test of the self-initiation account.

Together, the present findings show that self-related sensorimotor agency contributes to the motivation to exert effort, and that an apathy-like state can be induced in healthy individuals by disrupting the relationship between action and outcome. As such, the present paradigm offers a means of studying apathy through controlled experimental induction of an apathy-like state in addition to correlational analysis with a person’s apathy trait. As disrupted agency and apathy co-occur across a range of neurological and psychiatric conditions, our findings advance basic understanding of motivational behavior and suggest that disruptions of agency and related changes in self-monitoring during action control may contribute to apathy.

## 4 Methods

### Preregistration and ethics

The study was preregistered at the Open Science Framework before data collection (https://doi.org/10.17605/OSF.IO/RWFP6) and approved by the École Polytechnique Fédérale de Lausanne’s Human Research Ethics Committee (HREC000600). All participants provided informed consent in accordance with the Declaration of Helsinki. Analyses that deviate from or extend the preregistration are identified as such below.

### Study population

Eighty-one healthy adults (42 females; age 27.5 ± 4.9 years, range 18–35) were recruited via Prolific (Palan & Schitter, 2018). Participants were right-handed, US-based and fluent in English, with no history of neurological or psychiatric disorder, substance use disorder, chronic medical illness or medication affecting cognition or motor control, and no long nails that could impair key tapping. The median completion time was 2 h 12 min, and participants received £13.14 (£6 per hour) plus a performance-based bonus of up to £6. Trait apathy spanned the typical to clinical range (DAS total 22.0 ± 9.2; 4 of 77 participants at or above the clinical cut-off of 39), so we treated it as a continuous measure rather than comparing groups (Supplementary Table S1; questionnaires were completed by 77 participants owing to a technical issue).

We targeted 100 participants, based on a power analysis using effect sizes from our previous in-lab study (see preregistration). Of the 100 participants who began the study, 7 failed the calibration or validation phase and were excluded before the main task. Of the 93 who started the main task, 12 were excluded because of incomplete or corrupted data (e.g., internet connectivity issues), leaving a final sample of 81.

### Apparatus and materials

The experiment ran online on LNCO.ai (Mijsters & Farah, 2026), a custom web platform for remote behavioral experiments built on the Graasp framework (Gillet et al., 2022), with the task implemented in jsPsych (de Leeuw et al., 2023). Participants accessed it directly from Prolific. The platform is hosted on Amazon Web Services, with data stored in Switzerland in compliance with the GDPR and Swiss data protection law, and runs in all modern browsers on desktop and laptop computers. Questionnaires were administered and stored using REDCap (Research Electronic Data Capture), a secure web-based platform for research data collection hosted at EPFL (Harris et al., 2009, 2019).

The effort task required participants to tap the ‘F’ key repeatedly with the left index finger (digit 2, D2; digits numbered D1–D5 from thumb to little finger) for 7 s. To standardize hand posture and prevent circumvention, participants held down five anchor keys throughout: ‘A’ (left D5), ‘W’ (left D4), ‘E’ (left D3), the spacebar (left D1) and the right arrow key (right D2). Holding the anchor keys started a 3 s countdown, after which participants tapped while keeping all anchor keys pressed. A thermometer display (the bar) gave real-time feedback: a red ‘mercury’ bar rose with each tap and decayed at a constant rate, so that continuous tapping was needed to maintain its level. The increment per tap was set from each participant’s maximum tapping speed (MTS; see Procedure), so that tapping at MTS for the full 7 s would bring the bar to the top of the thermometer at trial end. The five effort levels were blue target zones of 18% of thermometer height, centered at 14, 32, 50, 68 and 86%, and participants aimed to end the 7 s with the mercury inside the zone. On each trial, the zone’s center was jittered slightly (SD 0.6%, within ±3%). Because each zone had an upper as well as a lower bound, participants could not succeed by simply tapping as fast as possible: they had to monitor the bar and adjust their tapping rate, which made success depend on the visual feedback and therefore on the conflict manipulation. A trial failed if an anchor key was released, tapping began before the go cue, or the mercury ended outside the target zone; failure was signaled on screen and earned no reward.

In conflict blocks, the mercury increment produced by each tap was delayed by an interval drawn independently for every tap from a normal distribution (mean 500 ms, SD 100 ms, range 0–1,000 ms), from the sixth tap of each trial onwards. Taps were registered on key release. Increments still pending at the end of the 7 s were not added to the final mercury level used to evaluate the trial. Because the delay was resampled on each tap, its duration could not be learned, and because each increment was delayed independently, the bar lagged behind the tapping by a variable interval throughout the trial rather than a single action–outcome event being delayed. In no-conflict blocks, the bar rose immediately with each tap. Calibration and validation trials were always performed without delay. Supplementary Video 1 shows one trial in each condition.

Each block started with three mandatory, unrewarded demonstration trials at a low, a medium and a high effort level, to familiarize the participant with the conflict condition of that block. After these trials, before any choices, participants rated “I felt I was in control of the bar’s movement” (agency) and “I found the task difficult” (difficulty) on seven-point scales (0 = not at all, 6 = extremely). At the end of each block, they completed a six-item state apathy questionnaire adapted from the Dimensional Apathy Scale (DAS; Radakovic & Abrahams, 2014), with two items per DAS dimension (Supplementary Table S5), each rated for the block just completed (0 = strongly disagree, 6 = strongly agree). They also rated attention, motivation, left-arm fatigue and overall tiredness (0 = none, 6 = highest). After the task, participants completed the DAS, the Lille Apathy Rating Scale (LARS; Sockeel et al., 2006), the Questionnaire for Impulsive-Compulsive Disorders (QUIP; Weintraub et al., 2012) and the Hospital Anxiety and Depression Scale (HADS; Zigmond & Snaith, 1983), taking about 20 min.

### Procedure

Participants completed, in order, informed consent, practice, calibration, validation, eight experimental blocks, a second calibration and the trait questionnaires. During practice, participants performed tapping trials until two were successful. During calibration, they performed six 7 s trials without conflict, and the median number of taps over the last three defined their MTS, from which all effort levels were derived; participants who failed to reach 15 taps in four or more trials were excluded. During validation, participants performed two trials without conflict at each of three effort levels (30–50%, 50–70% and 70–90% of MTS) and had to succeed on both at each level, with one re-attempt allowed at the high level; those who failed were excluded.

The main task followed a within-subject design. Each participant completed four conflict and four no-conflict blocks, split into two halves of four blocks, each containing two blocks of each condition in randomized order. Each block began with three demonstration trials in the block’s condition, after which participants gave the agency and difficulty ratings. Demonstration trials were repeated only if keys were released or the minimum number of taps was not reached; performance otherwise did not matter. Participants then made 75 choices, consisting of three repetitions of each combination of five reward levels (1, 5, 10, 20 or 40 points) and five effort levels (14–86% of thermometer height), in random order. Each offer showed the reward in points and the effort level on a static thermometer, and participants accepted or rejected it by key press, without a time limit.

Rejected offers earned nothing. After an acceptance, a 50% draw determined whether the tapping task had to be performed to earn the reward or the reward was given directly; this reduced the task’s duration while preserving the number of decisions. Participants were told that they might have to perform the task after accepting an offer. Each block ended with the state apathy questionnaire, the four block-end ratings and the cumulative earnings.

Points were converted to a bonus of up to £6 (about £0.0007 per point, the maximum corresponding to accepting and succeeding on all 600 offers). The second calibration after the main task assessed changes in MTS due to fatigue or practice.

### Data Analysis

#### General approach

Mixed-effects models and mediation analyses were fitted in R (version 4.4.3; R Core Team, 2025) with lme4 (version 2.0.6; Bates et al., 2015) and lmerTest (Kuznetsova et al., 2017); choice models were fitted in Python (version 3.11.9) with SciPy (Virtanen et al., 2020) and drift diffusion models with HDDM (version 1.0.1RC; Wiecki et al., 2013) in Python (version 3.9.13). Correlations were computed as Spearman’s ρ, because most variables were ordinal ratings or difference scores that departed from normality. Confidence intervals for correlations used the Bonett–Wright method (Bonett & Wright, 2000). Paired comparisons used Wilcoxon signed-rank tests, with descriptive effect sizes reported as dz. Unless stated otherwise, α = 0.05. Difference scores were computed as no conflict minus conflict, so increases under conflict appear as negative values.

#### Manipulation check and acceptance (preregistered)

Agency ratings were compared between conditions with a Wilcoxon signed-rank test. Trial-level acceptance (1 = accept, 0 = reject) was modeled with a generalized linear mixed model (binomial, logit link) including effort and reward (ordered factors, orthogonal polynomial contrasts), condition (treatment-coded, no conflict as reference), their interactions, and block (entered as a continuous linear covariate, coded 0–7). Deviating from the preregistered random-intercept model, the reported model included by-participant random intercepts and random slopes for condition, effort and reward (the latter two as linear level codes); the maximal model with polynomial random slopes was singular. The preregistered model, and refits excluding near-deterministic responders (≥95%, ≥99% and 100% identical responses), are reported in Supplementary Table S4. As exploratory robustness checks, we added a conflict × block interaction, and within-person-centered block-end ratings of arm fatigue and tiredness as covariates. Responses faster than 150 ms (6.3% of trials, 96% rejections) occurred at similar rates with and without conflict (6.0% vs. 6.6%; Wilcoxon p = 0.31), and were retained.

#### State apathy

State apathy was computed as the mean of the six items, each rated from 0 to 6, giving a score between 0 and 6 (647 blocks; one block missing because of a failed submission). Unlike the DAS total score, which sums 24 items (range 0–72), state apathy is expressed on a per-item scale, and differences in state apathy are numerically much smaller than differences in DAS totals. The effect of conflict was tested with a linear mixed model (state apathy ∼ conflict + block + (1 | participant)), and its stability over the session by adding a conflict × block interaction. The four other block-end ratings were analyzed with the same model. Reliability was assessed with Cronbach’s α and a multilevel generalizability analysis within each condition. Within- and between-person associations between state apathy and trial-level acceptance were tested with mixed-effects logistic regressions, decomposing state apathy into deviations from each participant’s condition mean and grand-mean-centered participant means.

#### Serial mediation

We tested whether the effect of conflict on acceptance was carried sequentially by agency and state apathy (conflict → agency → state apathy → acceptance) using block-level data (647 blocks, 81 participants), with acceptance in percent. Each path was estimated with a linear mixed model with by-participant random intercepts. Indirect effects were computed as products of path coefficients, for the serial pathway, for each mediator alone and for their sum, with 95% percentile confidence intervals from 5,000 participant-level bootstrap resamples. Robustness checks included a within-person estimator (participant-centered) and adjustment for the four other block-end ratings (Supplementary Section 4).

#### Trait apathy

The DAS asks about the past month and thus served as a stable baseline on the timescale of the experiment, compared with state apathy rated per block of a few minutes. Trait apathy (DAS total, n = 77) was related to overall acceptance, to the conflict-induced change in agency and acceptance, and to the conflict-induced change in drift rate (Spearman correlations). To separate baseline agency from sensitivity to conflict, we fitted a block-level linear mixed model, agency ∼ conflict × trait apathy (z) + block + (1 + conflict | participant), with no conflict as reference.

#### Choice models

We fitted choice models per participant, in which the probability of accepting was a logistic (softmax) function of the net value of accepting versus rejecting, with the inverse temperature fixed at 1. The baseline model ignored conflict. The value model added a conflict cost to the value of accepting. The precision model allowed conflict to scale the net value, which is equivalent to changing the inverse temperature, without shifting the choice bias. Two further variants allowed conflict to scale the effort or the reward term. Parameters were estimated by maximum likelihood (SciPy, L-BFGS-B, 20 random starts per fit). Participants who accepted or rejected at least 99% of offers were excluded (n = 7; final n = 74). Models were compared with BIC and random-effects Bayesian model selection (Stephan et al., 2009), reporting protected exceedance probabilities and the Bayesian omnibus risk (Rigoux et al., 2014). Model and parameter recovery were assessed by simulation (Supplementary Table S12).

#### Drift diffusion models

We fitted hierarchical drift diffusion models to choices and response times of all 81 participants, after excluding trials with response times below 0.15 s or above 5 s (8.4% of trials, mostly fast rejections). Nine models (M1–M9; Supplementary Table S13) varied whether conflict, effort and reward affected drift rate, boundary separation and starting-point bias. We used the default informative priors and an outlier probability of 0.05. Models were compared with DIC. We report M7: M8 and M9 had lower DIC but showed a trade-off between drift rate and starting point, and the conflict effects were the same across M7–M9. Posteriors were estimated with MCMC. Models M5–M9, including the reported model M7, were estimated with three chains of 8,000 samples each (3,000 burn-in, thinning 3); models M1–M4, used only in the initial model comparison, were estimated with a single chain of 5,000 samples with 1,000 burn-in. Convergence was checked with the Gelman–Rubin statistic R̂ (Gelman & Rubin, 1992) for models M5–M9 (M7: ≤ 1.002 for fixed effects; maximum 1.005 across group-level parameters), and fit was evaluated with posterior predictive checks (500 draws).

## Data availability

The main data supporting the results of this study are available within the paper and its Supplementary Information. The anonymized trial- and block-level data will be deposited on Zenodo upon publication (https://doi.org/10.5281/zenodo.25229592) and have been made available to the editors and reviewers for peer review. The study was preregistered on the Open Science Framework (https://doi.org/10.17605/OSF.IO/RWFP6).

## Code availability

All code, scripts and models needed to reproduce the findings, including the analysis pipelines in R and Python and the computational models, will be deposited on Zenodo upon publication (https://doi.org/10.5281/zenodo.25229592) and have been made available to the editors and reviewers for peer review.

## Author Contributions

Y.M., J.C.F., H.R., P.V., F.H., J.P., F.B. and O.B. conceived and designed the study. J.P. obtained ethics approval. Y.M., J.C.F., S.L. and L.G. implemented the task, and Y.M. and J.C.F. developed the experimental platform. Y.M. collected the data; L.G. and C.R. collected pilot data that informed the task design. Y.M., J.C.F. and F.M.V. analyzed the data, and P.V. and M.D.P. provided input on the computational modeling. Y.M. wrote the original draft, with input from J.C.F., F.B. and O.B. All authors reviewed and edited the manuscript. F.B. and O.B. supervised the project.

## Supporting information

Supplementary Results

