## Supplementary Results for "Self in Apathy: Loss of Agency Reduces Effort-Based Motivation by Lowering the Value of Actions"

#### 1 Participant Demographics and Questionnaire Ratings

| **Measure (N*)** | **Descriptive Statistics** |
| --- | --- |
| Age – Range 18 to 35 (N=81) | 27.5 ± 4.9 |
| Sex (Female / Male / Prefer not to Say) (N=81) | 42 / 37 / 2 |
| Apathy: DAS Total – Cut-off 39 (N=77) | 22.0 ± 9.2 (4/77 at or above cut-off) |
| Apathy: DAS Executive – Cut-off 14 (N=77) | 6.4 ± 4.7 (8/77 at or above cut-off) |
| Apathy: DAS Emotional – Cut-off 15 (N=77) | 7.7 ± 4.0 (4/77 at or above cut-off) |
| Apathy: DAS Initiation – Cut-off 16 (N=77) | 7.9 ± 4.4 (4/77 at or above cut-off) |
| Apathy: LARS-e Total (N=77) | 49.5 ± 28.5 |
| Apathy: LARS-e Intellectual Curiosity (N=77) | 23.7 ± 14.8 |
| Apathy: LARS-e Emotion (N=77) | 7.0 ± 5.2 |
| Apathy: LARS-e Action Initiation (N=77) | 10.9 ± 7.2 |
| Apathy: LARS-e Self-Awareness (N=77) | 7.9 ± 5.2 |
| Depression: HADS-D – Cut-off 11 (N=77) | 3.8 ± 3.1 (1/77 at or above cut-off) |
| Anxiety: HADS-A – Cut-off 11 (N=77) | 5.8 ± 3.7 (10/77 at or above cut-off) |
| Impulse Control: QUIP ICD Total (N=77) | 17.1 ± 12.3 |
| Impulse Control: QUIP RS Total (N=77) | 27.4 ± 19.2 |

**Table S1.** Participant demographic information and clinical rating scale results including cut-off counts.

* Due to a technical issue, surveys were only completed by 77/81 participants.

#### 2 Agency, Difficulty and Success Rate Effects of Visuomotor Conflict

As a manipulation check, participants rated agency (“I felt I was in control of the bar’s movement.”) and difficulty (“I found the task difficult.”) on 7-point scales after the three demonstration trials at the start of each block. Agency was lower under visuomotor conflict (see Results), and difficulty was higher ($M = 2.44 \pm 1.57$ without conflict vs. $3.71 \pm 1.22$ with conflict; Wilcoxon signed-rank test on participant-level means over the four blocks per condition: $W = 293.5$, $p < 0.001$).

Visuomotor conflict delayed the visual feedback that participants used to guide their tapping and therefore also reduced objective task performance. Success rate was defined as the proportion of accepted trials on which tapping was required and completed within the target zone, excluding false starts and trials with invalid outcome codes. Success rate was lower under conflict ($W = 211$, $p < 0.001$).

##### Parallel Mediation

Because conflict also made the task harder, both subjectively and objectively, we tested whether difficulty or task success could account for the link between agency and acceptance. We used a parallel mediation model with conflict as predictor, agency, rated difficulty and success rate as simultaneous mediators, and block-level acceptance rate (percentage of offers accepted) as outcome. Each path was estimated with a linear mixed model with by-participant random intercepts (lme4 and lmerTest), as in the serial mediation (Supplementary Section 5). The analysis included the 587 blocks (81 participants) with at least one accepted trial with valid tapping, for which success rate is defined, so estimates differ slightly from those of the serial mediation (e.g., conflict → agency). Confidence intervals for indirect effects are percentile intervals from 5,000 participant-level bootstrap resamples; all resamples converged. As a sensitivity analysis, the model was refitted to participant-centered data with ordinary least squares (within-person estimates), using the same bootstrap.

Conflict reduced agency ($\beta = -1.98$, $t = -17.81$, $p < 0.001$), increased rated difficulty ($\beta = 1.42$, $t = 12.42$, $p < 0.001$) and reduced success rate ($\beta = -0.13$, $t = -10.64$, $p < 0.001$). With all three mediators in the model, agency was associated with acceptance ($\beta = 1.74$ percentage points per rating point, $t = 2.51$, $p = 0.012$), as was success rate ($\beta = 14.90$ percentage points between 0% and 100% success, $t = 2.82$, $p = 0.005$), whereas rated difficulty was not ($\beta = -0.45$, $t = -0.68$, $p = 0.49$). Only the indirect effect via agency excluded zero (−3.43 percentage points, 95% CI [−7.25, −0.07]; via success rate: −1.98 [−4.05, 0.18]; via difficulty: −0.64 [−3.49, 2.18]). The total indirect effect was −6.05 [−9.17, −2.82] (total effect: $\beta = -5.62$, $t = -3.63$, $p < 0.001$), and the direct effect of conflict was not significant ($\beta = 0.43$, $t = 0.21$, $p = 0.83$). The same pattern held within participants (via agency: −3.46 [−7.46, −0.01]; via success rate: −2.13 [−4.31, 0.01]; via difficulty: −0.31 [−3.21, 2.65]). However, the indirect effects via agency and difficulty did not differ significantly from each other (difference = −2.79 [−9.05, 3.02]), and the two ratings were correlated within participants ($\rho = -0.60$; $\rho = -0.47$ after partialling out conflict). These data therefore show that agency contributed to the effect of conflict on acceptance over and above difficulty and task success, but not that it is the stronger pathway.

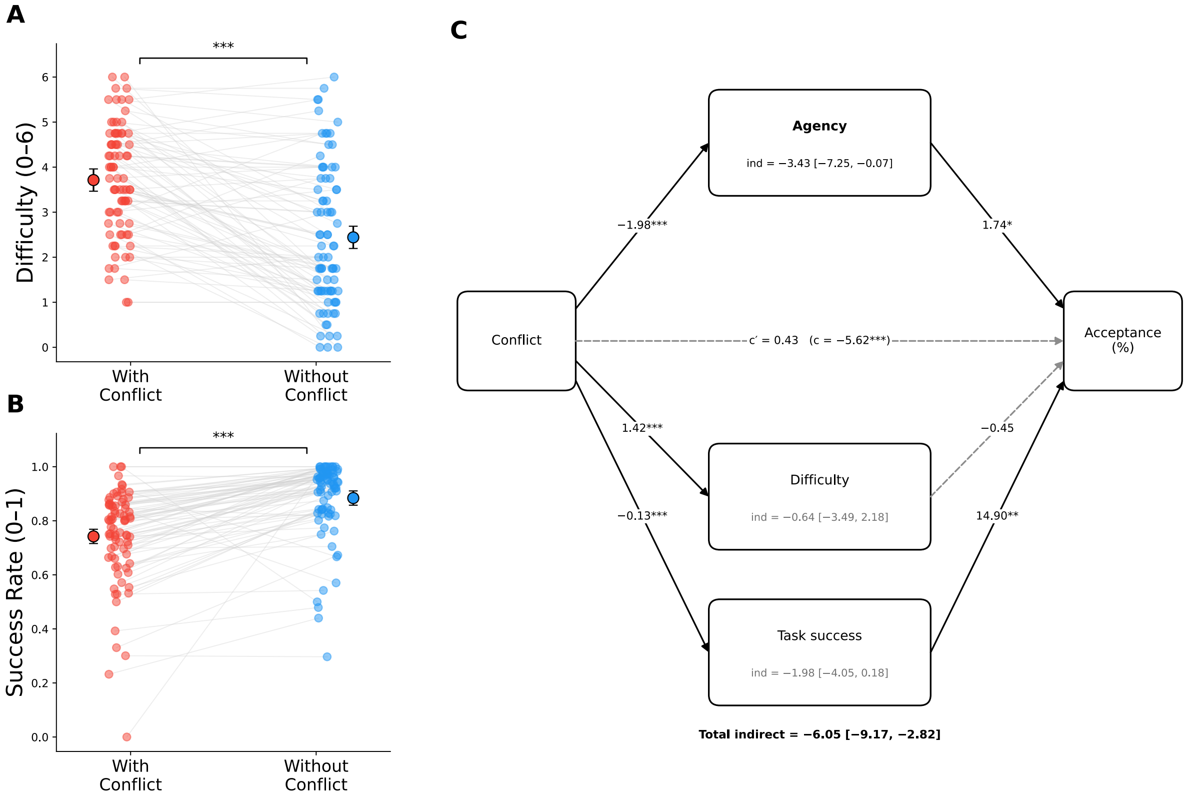


**Fig. S1. A)** Difficulty ratings were higher in blocks with visuomotor conflict than in blocks without. **B)** Success rate was lower in blocks with visuomotor conflict than in blocks without. **C)** Parallel mediation model from visuomotor conflict to acceptance rate (%) through agency, rated difficulty and success rate, entered as simultaneous mediators. Path coefficients are from linear mixed models; mediator boxes show the indirect effect with its 95% bootstrap confidence interval (5,000 resamples). Solid arrows, $p < 0.05$; dashed arrows, not significant.

### 3 Mixed-Effects Model Specification

Trial-level acceptance decisions (0 = reject, 1 = accept) were modeled with a generalized linear mixed-effects model (binomial family, logit link) fitted by maximum likelihood using the Laplace approximation, implemented in the lme4 package (v 2.0.6) in R (v 4.4.3). The full specification was:

*acceptance ~ conflict × effort × reward + block + (1 + conflict + effort + reward | participant)*

Visuomotor conflict was treatment-coded with the no-conflict condition as reference, such that the coefficient for conflict represents the change in log-odds of acceptance relative to no-conflict. Effort and reward were entered as ordered factors (5 levels each) with orthogonal polynomial contrasts, allowing the model to capture linear, quadratic, cubic and quartic components of the response to each parameter without assuming linearity in the underlying stimulus values. Block was entered as a continuous covariate to account for changes in acceptance over the course of the session.

We first fitted the maximal random-effects structure, with all polynomial components of effort and reward as by-participant random slopes. This structure was singular. The reported model therefore includes by-participant random intercepts and random slopes for conflict, and for effort and reward entered as numeric level codes (0–4). It converged without warnings and its random-effects covariance matrix was not singular.

The model was fitted to 48,600 trials from 81 participants. Random-effects variances were 31.7 (SD = 5.6) for the by-participant intercept, 2.1 (SD = 1.4) for the conflict slope, 0.4 (SD = 0.7) for the effort slope, and 2.3 (SD = 1.5) for the reward slope. Intercept–slope correlations were −0.04 (conflict), −0.18 (effort) and −0.48 (reward); correlations among slopes ranged from −0.17 to 0.07. The full fixed-effects coefficient table is reported in Table S2 and omnibus Type III Wald tests in Table S3. We note that the design was powered to detect main effects of conflict, effort and reward and their two-way interactions. Higher-order polynomial terms were included to model the shape of the effort and reward responses, not as hypothesis tests, and are not interpreted unless discussed in the main text.

| Fixed effect | Estimate | SE | z | p |
|---|---:|---:|---:|---:|
| **Intercept** | **3.603** | **0.531** | **6.783** | **< 0.001** |
| **Conflict** | **−0.871** | **0.171** | **−5.099** | **< 0.001** |
| **Effort (linear)** | **−1.554** | **0.247** | **−6.296** | **< 0.001** |
| Effort (quadratic) | 0.046 | 0.054 | 0.859 | 0.390 |
| Effort (cubic) | −0.006 | 0.053 | −0.112 | 0.911 |
| Effort (4th order) | −0.045 | 0.053 | −0.849 | 0.396 |
| **Reward (linear)** | **6.034** | **0.550** | **10.971** | **< 0.001** |
| **Reward (quadratic)** | **0.334** | **0.061** | **5.486** | **< 0.001** |
| Reward (cubic) | 0.020 | 0.055 | 0.375 | 0.708 |
| **Reward (4th order)** | **−0.244** | **0.051** | **−4.783** | **< 0.001** |
| **Block** | **−0.562** | **0.009** | **−64.122** | **< 0.001** |
| **Conflict × Effort (linear)** | **−0.152** | **0.078** | **−1.958** | **0.050** |
| Conflict × Effort (quadratic) | −0.009 | 0.075 | −0.121 | 0.903 |
| Conflict × Effort (cubic) | −0.056 | 0.074 | −0.758 | 0.448 |
| Conflict × Effort (4th order) | 0.021 | 0.074 | 0.285 | 0.776 |
| **Conflict × Reward (linear)** | **−0.231** | **0.093** | **−2.494** | **0.013** |
| Conflict × Reward (quadratic) | −0.047 | 0.080 | −0.581 | 0.561 |
| Conflict × Reward (cubic) | 0.005 | 0.075 | 0.066 | 0.948 |
| Conflict × Reward (4th order) | 0.125 | 0.071 | 1.763 | 0.078 |
| Effort (linear) × Reward (linear) | −0.117 | 0.139 | −0.841 | 0.400 |
| Effort (quadratic) × Reward (linear) | −0.137 | 0.127 | −1.076 | 0.282 |
| Effort (cubic) × Reward (linear) | 0.160 | 0.126 | 1.272 | 0.203 |
| Effort (4th order) × Reward (linear) | 0.003 | 0.127 | 0.021 | 0.984 |
| **Effort (linear) × Reward (quadratic)** | **0.262** | **0.126** | **2.081** | **0.037** |
| Effort (quadratic) × Reward (quadratic) | 0.024 | 0.122 | 0.200 | 0.842 |
| Effort (cubic) × Reward (quadratic) | 0.045 | 0.121 | 0.368 | 0.713 |
| Effort (4th order) × Reward (quadratic) | −0.012 | 0.122 | −0.100 | 0.920 |
| Effort (linear) × Reward (cubic) | 0.083 | 0.119 | 0.695 | 0.487 |

| | | | | |
|---|---:|---:|---:|---:|
| Effort (quadratic) × Reward (cubic) | 0.083 | 0.118 | 0.705 | 0.481 |
| Effort (cubic) × Reward (cubic) | 0.151 | 0.117 | 1.284 | 0.199 |
| Effort (4th order) × Reward (cubic) | 0.142 | 0.117 | 1.213 | 0.225 |
| Effort (linear) × Reward (4th order) | 0.214 | 0.113 | 1.886 | 0.059 |
| Effort (quadratic) × Reward (4th order) | −0.121 | 0.112 | −1.079 | 0.281 |
| Effort (cubic) × Reward (4th order) | 0.032 | 0.112 | 0.285 | 0.776 |
| Effort (4th order) × Reward (4th order) | −0.031 | 0.112 | −0.278 | 0.781 |
| Conflict × Effort (linear) × Reward (linear) | 0.159 | 0.180 | 0.885 | 0.376 |
| Conflict × Effort (quadratic) × Reward (linear) | 0.101 | 0.176 | 0.574 | 0.566 |
| Conflict × Effort (cubic) × Reward (linear) | 0.023 | 0.175 | 0.132 | 0.895 |
| Conflict × Effort (4th order) × Reward (linear) | −0.129 | 0.175 | −0.740 | 0.459 |
| Conflict × Effort (linear) × Reward (quadratic) | 0.009 | 0.172 | 0.052 | 0.958 |
| Conflict × Effort (quadratic) × Reward (quadratic) | 0.296 | 0.170 | 1.744 | 0.081 |
| Conflict × Effort (cubic) × Reward (quadratic) | 0.009 | 0.169 | 0.054 | 0.957 |
| Conflict × Effort (4th order) × Reward (quadratic) | 0.086 | 0.169 | 0.511 | 0.609 |
| Conflict × Effort (linear) × Reward (cubic) | −0.025 | 0.165 | −0.153 | 0.879 |
| Conflict × Effort (quadratic) × Reward (cubic) | −0.058 | 0.164 | −0.356 | 0.722 |
| Conflict × Effort (cubic) × Reward (cubic) | −0.101 | 0.163 | −0.616 | 0.538 |
| Conflict × Effort (4th order) × Reward (cubic) | −0.161 | 0.163 | −0.988 | 0.323 |
| Conflict × Effort (linear) × Reward (4th order) | −0.019 | 0.159 | −0.120 | 0.904 |
| Conflict × Effort (quadratic) × Reward (4th order) | 0.107 | 0.157 | 0.683 | 0.495 |
| Conflict × Effort (cubic) × Reward (4th order) | −0.083 | 0.157 | −0.533 | 0.594 |
| Conflict × Effort (4th order) × Reward (4th order) | 0.040 | 0.156 | 0.256 | 0.798 |

**Table S2.** Fixed effects from the reported GLMM. Parameter estimates, standard errors, z statistics, and p values for the fixed effects included in the reported model predicting acceptance rate. Effort and reward were modeled using polynomial contrasts.

| Effect | Wald $\chi^2$ | df | p |
|---|---:|---:|---:|
| **Intercept** | **46.006** | **1** | **< 0.001** |
| **Conflict** | **25.999** | **1** | **< 0.001** |
| **Effort** | **40.966** | **4** | **< 0.001** |
| **Reward** | **171.346** | **4** | **< 0.001** |
| **Block** | **4111.633** | **1** | **< 0.001** |
| Conflict × Effort | 4.517 | 4 | 0.341 |
| *Conflict × Reward* | *9.451* | *4* | *0.051* |
| Effort × Reward | 16.777 | 16 | 0.400 |
| Conflict × Effort × Reward | 7.358 | 16 | 0.966 |

**Table S3.** Type III tests of fixed effects. Type III Wald $\chi^2$ tests for the fixed effects and interactions in the reported model predicting acceptance rate.

#### Robustness to Near-Deterministic Responders

As preregistered, we refitted the model after excluding participants who accepted or declined at least 95%, 99% or 100% of offers. This excluded 10, 7 and 6 participants; all six excluded at 100% had accepted every offer. We repeated all fits with the preregistered random-intercept model (Table S4).

The main effects were unaffected. Conflict reduced acceptance at every threshold (reported model: $\beta = -0.85$ to $-0.89$; preregistered model: $\beta = -0.44$ to $-0.45$; all $p < 0.001$), and the effort, reward and block effects remained significant throughout.

The two-way interactions were less stable. In the reported model, the linear conflict × reward term was consistent ($\beta = -0.23$, $p = 0.012$–$0.013$), whereas the linear conflict × effort term was at the threshold of significance ($\beta = -0.15$ to $-0.16$, $p = 0.037$–$0.051$). In the preregistered model, this pattern reversed: the linear conflict × effort term was significant ($\beta = -0.14$ to $-0.15$, $p = 0.014$–$0.016$) and the linear conflict × reward term was not ($p = 0.11$–$0.18$). Omnibus tests of both interactions were non-significant in nearly all fits. The exceptions were conflict × reward in the reported model at the 99% and 100% thresholds ($p = 0.049$ each). The conflict main effect is therefore robust to exclusions and model specification, whereas its modulation by effort and reward is small and depends on the random-effects structure.

| Term | All | Excl. ≥95% | Excl. ≥99% | Excl. 100% |
| --- | --- | --- | --- | --- |
| **A. Reported model (block + random slopes)** | | | | |
| **Conflict** | **−0.87 (0.17) [<0.001]** | **−0.85 (0.18) [<0.001]** | **−0.88 (0.17) [<0.001]** | **−0.89 (0.17) [<0.001]** |
| **Effort (linear)** | **−1.55 (0.25) [<0.001]** | **−1.54 (0.26) [<0.001]** | **−1.58 (0.25) [<0.001]** | **−1.58 (0.25) [<0.001]** |
| **Reward (linear)** | **6.03 (0.55) [<0.001]** | **6.33 (0.58) [<0.001]** | **6.24 (0.56) [<0.001]** | **6.25 (0.55) [<0.001]** |
| **Block** | **−0.56 (0.01) [<0.001]** | **−0.57 (0.01) [<0.001]** | **−0.56 (0.01) [<0.001]** | **−0.56 (0.01) [<0.001]** |
| **Conflict × Effort (linear)** | **−0.15 (0.08) [0.050]** | **−0.16 (0.08) [0.037]** | −0.15 (0.08) [0.051] | **−0.15 (0.08) [0.050]** |
| **Conflict × Reward (linear)** | **−0.23 (0.09) [0.013]** | **−0.23 (0.09) [0.013]** | **−0.23 (0.09) [0.012]** | **−0.23 (0.09) [0.012]** |
| Conflict × Effort, omnibus | $\chi^2(4) = 4.52$ [0.341] | $\chi^2(4) = 5.45$ [0.244] | $\chi^2(4) = 4.53$ [0.339] | $\chi^2(4) = 4.52$ [0.340] |
| **Conflict × Reward, omnibus** | $\chi^2(4) = 9.45$ [0.051] | $\chi^2(4) = 9.38$ [0.052] | **$\chi^2(4) = 9.55$ [0.049]** | **$\chi^2(4) = 9.53$ [0.049]** |
| **B. Preregistered model (random intercepts, no block)** | | | | |
| **Conflict** | **−0.45 (0.03) [<0.001]** | **−0.44 (0.03) [<0.001]** | **−0.45 (0.03) [<0.001]** | **−0.45 (0.03) [<0.001]** |
| **Effort (linear)** | **−0.76 (0.04) [<0.001]** | **−0.75 (0.04) [<0.001]** | **−0.76 (0.04) [<0.001]** | **−0.76 (0.04) [<0.001]** |
| **Reward (linear)** | **3.19 (0.05) [<0.001]** | **3.19 (0.05) [<0.001]** | **3.18 (0.05) [<0.001]** | **3.18 (0.05) [<0.001]** |
| **Conflict × Effort (linear)** | **−0.15 (0.06) [0.014]** | **−0.14 (0.06) [0.016]** | **−0.14 (0.06) [0.015]** | **−0.15 (0.06) [0.014]** |
| Conflict × Reward (linear) | −0.08 (0.06) [0.172] | −0.10 (0.06) [0.108] | −0.09 (0.06) [0.163] | −0.08 (0.06) [0.179] |
| Conflict × Effort, omnibus | $\chi^2(4) = 6.24$ [0.182] | $\chi^2(4) = 6.14$ [0.189] | $\chi^2(4) = 6.15$ [0.189] | $\chi^2(4) = 6.27$ [0.180] |
| Conflict × Reward, omnibus | $\chi^2(4) = 7.73$ [0.102] | $\chi^2(4) = 9.20$ [0.056] | $\chi^2(4) = 7.97$ [0.093] | $\chi^2(4) = 7.62$ [0.106] |
| N participants / trials | 81 / 48,600 | 71 / 42,600 | 74 / 44,400 | 75 / 45,000 |

**Table S4.** GLMM estimates after excluding near-deterministic responders. $\beta$ (SE) [p]. Omnibus rows are Type III Wald tests (4 df). All models converged without warnings and none was singular. Coefficients are on the conditional log-odds scale. Their magnitude depends on the random-effects structure, so values are comparable within a panel but not between panels.

##### Stability of the Conflict Effect over the Session

To test whether the conflict effect reflected accumulating fatigue, we added a conflict × block interaction to the reported model. This improved fit ($\chi^2(1) = 6.96$, $p = 0.008$), but the interaction was positive ($\beta = 0.044$, $SE = 0.016$, $z = 2.66$): the conflict effect attenuated over the session, from $\beta = -1.04$ in the first block to approximately −0.73 in the last, rather than increasing as expected if conflict acted through fatigue.

To test whether fatigue accounted for the conflict effect, we added within-person-centered block-end ratings of arm fatigue and tiredness (see Section 4) as covariates to the reported acceptance model. Both ratings predicted acceptance (tiredness: $\beta = -0.18$, $SE = 0.03$, $p < 0.001$; arm fatigue: $\beta = 0.09$, $SE = 0.03$, $p = 0.001$) and improved fit ($\chi^2(2) = 49.9$, $p < 0.001$), but the conflict effect was virtually unchanged ($\beta = -0.849$, $SE = 0.173$, $z = -4.92$, $p < 0.001$; without covariates on the same trials: $\beta = -0.859$, $SE = 0.172$).

#### 4 State Measures

##### State Apathy Measure

State apathy was measured at the end of each block with six items adapted from the Dimensional Apathy Scale, two per apathy dimension (Table S5). One block from one participant was missing because of a failed questionnaire submission, leaving 647 blocks.

| Item | DAS dimension | Scoring |
|---|---|---|
| It was difficult to keep my mind on the task. | Executive | |
| It was hard to work out how to complete the task successfully. | Executive | |
| I felt satisfied when I saw that I was succeeding in the task. | Emotional | Reversed |
| I felt indifferent about my performance in the task. | Emotional | |
| I felt that I needed a push to continue tapping until the end of the task. | Initiation | |
| I was continuously trying to perform the task better. | Initiation | Reversed |

**Table S5**. State apathy items. Each item was adapted from a DAS item of the indicated dimension and rated for the preceding block. The state apathy score was the mean of the six items, with reversed items recoded.

The measure showed modest internal consistency (Cronbach’s $\alpha = 0.68$ in no-conflict and 0.60 in conflict blocks), as expected for a short measure sampling three apathy dimensions. In a multilevel generalizability analysis within each condition (Cranford et al., 2006; Lane & Shrout, 2010), participants’ average scores were reliable (RkR = 0.88 and 0.89), and within-person change was fairly reliable (Rc = 0.43 and 0.54). Average state apathy correlated with trait apathy (DAS total; $\rho = 0.28$, $p = 0.015$, $N = 77$).

#### Other Block-End Ratings

At the start of the task and at the end of each block, participants also rated their attention, motivation, left-arm fatigue and overall tiredness (0 = none, 6 = highest; Table S6). Over the session, attention and motivation declined and fatigue and tiredness rose (block effects, all $p < 0.001$).

Conflict lowered motivation ($\beta = -0.17$, $p = 0.010$, dz = 0.30), but did not significantly change attention ($p = 0.17$), arm fatigue ($p = 0.21$) or tiredness ($\beta = 0.14$, $p = 0.051$). Its effect on state apathy (dz = −0.46) was the largest of the five measures.

Within participants, state apathy correlated moderately with each rating ($|\rho| = 0.28–0.43$). This is weaker than attention correlated with motivation ($\rho = 0.57$) or fatigue with tiredness ($\rho = 0.50$), so state apathy is related to these states but not redundant with them.

| Measure | Baseline | No conflict | Conflict | Conflict β [p] | Block β [p] | dz | ρ with state apathy |
|---|---|---|---|---|---|---|---|
| **State apathy** | **–** | **2.27 (0.92)** | **2.49 (0.86)** | **0.22 [<0.001]** | **0.09 [<0.001]** | **−0.46** | **–** |
| Attention | 5.73 (0.50) | 5.25 (1.10) | 5.18 (1.20) | −0.08 [0.167] | −0.11 [<0.001] | 0.17 | −0.43 [<0.001] |
| **Motivation** | **5.48 (0.81)** | **4.85 (1.18)** | **4.68 (1.39)** | **−0.17 [0.010]** | **−0.11 [<0.001]** | **0.30** | **−0.40 [<0.001]** |
| Left-arm fatigue | 3.00 (1.88) | 3.73 (1.78) | 3.82 (1.78) | 0.09 [0.207] | 0.11 [<0.001] | −0.14 | 0.28 [<0.001] |
| *Overall tiredness* | *2.10 (1.63)* | *3.51 (1.75)* | *3.65 (1.76)* | *0.14 [0.051]* | *0.16 [<0.001]* | *−0.25* | *0.38 [<0.001]* |

**Table S6.** Block-end ratings by condition. Values are M (SD) of participant means. Baseline ratings were collected after calibration, before the first block. Conflict and block effects are from linear mixed models (rating ~ conflict + block + (1 | participant)). dz is the standardized paired difference (no conflict minus conflict). $\rho$ is the within-participant Spearman correlation with state apathy, using deviations from each participant’s condition mean.

#### State Apathy and Acceptance

Blocks rated as more apathetic within a condition were blocks with fewer accepted offers, and participants with higher average state apathy accepted fewer offers overall (Table S7).

The within-person association was essentially unchanged when the four other ratings were added as within- and between-person covariates ($\beta = -1.05 \rightarrow -0.99$). The same held when motivation, which overlaps conceptually with apathy, was left out of the covariate set ($\beta = -0.98$). The between-person association, by contrast, was attenuated by the covariates ($\beta =$

$-1.15 \rightarrow -0.72$, $p = 0.248$), indicating that stable individual differences in state apathy share variance with general motivation and tiredness.

The within-person serial indirect effect of conflict on acceptance through agency and state apathy was reduced but remained after adjustment for the four ratings (−1.96 pp, [−3.32, −0.93] unadjusted; −1.21 pp, [−2.19, −0.38] adjusted; −1.25 pp, [−2.24, −0.42] without motivation).

| | **Unadjusted** | **+ all four ratings** | **+ ratings except motivation** |
| --- | --- | --- | --- |
| **State apathy, within-person** | **−1.05 (0.36) [0.004]** | **−0.99 (0.38) [0.009]** | **−0.98 (0.38) [0.009]** |
| **State apathy, between-person** | **−1.15 (0.50) [0.020]** | −0.72 (0.63) [0.248] | −1.07 (0.62) [0.085] |

**Table S7.** State apathy as a predictor of trial-level acceptance. $\beta$ (SE) [p] per rating point, from mixed-effects logistic regressions of trial-level acceptance. All models include conflict, block, effort and reward, with by-participant random intercepts and random within-person slopes for state apathy. Within-person components are deviations from each participant’s mean in that condition; between-person components are grand-mean-centered participant means. Covariate coefficients are not shown: the ratings were made after each block and partly reflect its choices (e.g., arm fatigue after accepting more effortful offers).

#### Item-Level Robustness

The conflict effect was largest for “It was hard to work out how to complete the task successfully” ($\beta = 0.65$, $p < 0.001$), followed by the reverse-scored “I felt satisfied when I saw that I was succeeding in the task” ($\beta = 0.23$, $p < 0.001$). These items were adapted from the DAS, from its executive and emotional dimensions respectively, and capture components of apathy as defined in that scale. In the present task, however, they also refer to task performance, which conflict objectively impaired. We therefore repeated the key analyses without these performance-related items (Table S8). Without the difficulty item, conflict still increased state apathy ($\beta = 0.14$, $p = 0.002$, $dz = 0.31$). The conflict-induced change in state apathy still correlated with the changes in agency ($\rho = -0.35$) and acceptance ($\rho = -0.36$), and the serial indirect effect remained (−1.30 pp, [−2.29, −0.55]). Removing both performance-related items gave the same pattern ($\beta = 0.11$, $p = 0.022$; serial indirect −1.07 pp, [−1.92, −0.40]).

The effects of conflict on state apathy are therefore not reducible to these items, although they are roughly a third to a half smaller without them.

| | **6 items** | **5 items** | **4 items** |
| --- | --- | --- | --- |
| **Conflict → state apathy, β [p]** | 0.22 [<0.001] | 0.14 [0.002] | 0.11 [0.022] |
| **dz** | −0.46 | −0.31 | −0.24 |
| **ρ Δagency–Δstate apathy [p]** | −0.50 [<0.001] | −0.35 [0.001] | −0.32 [0.004] |
| **ρ Δstate apathy–Δacceptance [p]** | −0.49 [<0.001] | −0.36 [<0.001] | −0.36 [0.001] |
| **Agency → state apathy, β [p]** | −0.083 [<0.001] | −0.058 [0.002] | −0.055 [0.006] |
| **State apathy → acceptance, β [p]** | −11.86 [<0.001] | −11.98 [<0.001] | −10.30 [<0.001] |
| **Serial indirect, pp [95% CI]** | −1.86 [−3.02, −0.93] | −1.30 [−2.29, −0.55] | −1.07 [−1.92, −0.40] |
| **Indirect via agency only, pp [95% CI]** | −1.98 [−4.11, 0.11] | −2.54 [−4.75, −0.42] | −2.76 [−5.00, −0.62] |
| **Direct effect, pp [p]** | −0.78 [0.656] | −1.21 [0.486] | −1.45 [0.409] |

**Table S8.** Key state apathy results by item set. The 5-item set excludes “It was hard to work out how to complete the task successfully”; the 4-item set also excludes “I felt satisfied when I saw that I was succeeding in the task”. $\Delta$ = no conflict minus conflict, per participant. Mediation as in Table S9, with CIs from 2,000 participant-level bootstrap resamples. $\Delta$s computed from the block-level mediation data, so the 6-item $\rho$ differs slightly from Fig. 5C/D.

### 5 Serial Mediation: Full Model

The serial mediation in the main text (Fig. 6) estimated each path with a linear mixed model with by-participant random intercepts on block-level data (647 blocks, 81 participants), with acceptance in percent. Indirect effects are products of path coefficients, with percentile confidence intervals from 5,000 participant-level bootstrap resamples (Table S9).

Besides the serial pathway (−1.86 pp, [−3.04, −0.93]; 35% of the total effect), the model contains two further specific indirect effects: via agency alone (−1.98 pp, [−4.13, 0.16]) and via state apathy alone (−0.74 pp, [−2.11, 0.44]). Together, the indirect effects accounted for 85% of the total effect (−4.57 pp, [−7.41, −1.95]). Conflict did not affect state apathy beyond its effect on agency ($\beta = 0.06$, $p = 0.29$). A within-person estimator gave the same serial indirect effect (−1.96 pp, [−3.32, −0.93]). State apathy was rated at the end of each block but referred retrospectively to the block just completed, so it indexes the state during which the choices were made. Because the rating followed those choices, however, it may also have been informed by them; the model therefore tests an ordering consistent with our hypothesis rather than establishing its direction.

| Path | **Estimate** |
| --- | --- |
| **$a_1$: Conflict → Agency** | −1.89 (0.11) [<0.001] |
| **$a_2$: Conflict → State apathy** | 0.06 (0.06) [0.286] |
| **$d_{21}$: Agency → State apathy** | −0.08 (0.02) [<0.001] |
| **$b_1$: Agency → Acceptance** | 1.05 (0.55) [0.058] |
| **$b_2$: State apathy → Acceptance** | −11.86 (1.19) [<0.001] |
| **$c'$: Conflict → Acceptance (direct)** | −0.78 (1.75) [0.656] |
| **c: Conflict → Acceptance (total)** | −5.35 (1.54) [<0.001] |
| **Indirect: serial** | −1.86 [−3.04, −0.93] |
| **Indirect: via agency only** | −1.98 [−4.13, 0.16] |
| **Indirect: via state apathy only** | −0.74 [−2.11, 0.44] |
| **Indirect: total** | −4.57 [−7.41, −1.95] |
| **Proportion mediated: serial** | 0.35 [0.17, 0.63] |
| **Proportion mediated: total** | 0.85 [0.40, 1.42] |
| **Within-person: serial indirect** | −1.96 [−3.32, −0.93] |
| **Within-person: direct effect** | −0.94 [−3.66, 1.75] |

**Table S9.** Serial mediation. Paths are $\beta$ (SE) [p] from linear mixed models with by-participant random intercepts. Indirect effects are estimates [95% percentile bootstrap CI, 5,000 participant-level resamples]. Acceptance is in percent and indirect and total effects in percentage points. Agency and state apathy are on 0–6 scales. Within-person rows use participant-centered OLS.

### 6 Softmax Choice Modeling

#### Models and Fitting

We fitted five choice models to each participant’s trial-level accept/reject decisions (Table S10). In all models, the probability of accepting an offer was $P = \text{logistic}(SV)$. The inverse temperature was fixed at 1: a free inverse temperature multiplies every value weight, so only the products would be identified. Effort (E) and reward (R) were z-scored, and conflict (C) was coded 0 = no conflict, 1 = conflict.

Parameters were estimated per participant by maximum likelihood (L-BFGS-B, 20 random starts per fit; bounds [−20, 20] for the bias, [−0.999, 19] for the conflict precision term $\beta_c$ so that precision ($1 + \beta_c$) remained positive, and [−20, 20] for the remaining weights). The best solution was typically reached from all 20 starts. Seven of 370 fits had an estimate at a bound: the bias in one value-based fit and $\beta_c$ in six precision-model fits. Seven participants who accepted or rejected at least 99% of offers were excluded, because their choices do not constrain the parameters (six accepted every offer, one 99.5%), leaving $N = 74$.

Models were compared in two stages. Stage 1 tested whether conflict acted on value or on choice precision, comparing a value-based and a precision-based model against a baseline without conflict. Stage 2 tested whether the conflict cost in the value-based model interacted with the offer, comparing variants in which conflict scaled the effort cost or reward sensitivity with the baseline and value-based models. In both stages, we computed each participant’s BIC and entered −BIC/2 as an approximation of log model evidence into random-effects Bayesian model selection (Stephan et al., 2009), which allows different participants to be best described by different models. We report expected model frequencies, the estimated proportion of participants best described by each model, and protected exceedance probabilities (PXP), the probability that a model is the most frequent in the population. The PXP is corrected for the

Bayesian omnibus risk (BOR), the probability that all models are equally frequent (Rigoux et al., 2014).

| Model | Value function / choice rule | k |
|---|---|---|
| **Baseline** | $SV = b + k_r·R − k_e·E$ | 3 |
| **Value-based (= additive)** | $SV = b + k_r·R − k_e·E − k_c·C$ | 4 |
| **Precision** | $P = \text{logistic}((1 + β_c·C)·(k_r·R − k_e·E) + b)$ | 4 |
| **Conflict × effort** | $SV = b + k_r·R − (k_e + k_{ce}·C)·E$ | 4 |
| **Conflict × reward** | $SV = b + (k_r + k_{rc}·C)·R − k_e·E$ | 4 |

**Table S10.** Softmax models. In the precision model, conflict scales the value difference but not the bias, so a change in precision cannot mimic a constant cost.

#### Stage 1: Value vs. Precision

The value-based model fit better than the baseline (mean $ΔBIC = −14.33$, $SE = 3.80$) and the precision model ($ΔBIC = 11.68$). It was the best model for 35 of 74 participants (47.3%; precision 7, 9.5%; baseline 32, 43.2%) and had a PXP of 0.80 (precision 0.00, baseline 0.20; BOR $< 0.001$). In direct comparison, 55 participants (74.3%) were better fit by the value-based than by the precision model (Table S11).

Conflict did not systematically change decision precision (median $β_c = 0.03$, i.e., a 3% increase; negative in 45.9% of participants; Wilcoxon signed-rank test against zero, $W = 1198$, $p = 0.31$). By contrast, the conflict cost was positive in 74.3% of participants ($M = 0.54$, $SD = 2.59$, $Mdn = 0.47$; $W = 532$, $p < 0.001$). Relative to reward sensitivity, the cost had a median of 0.25 (IQR 0.01–0.85; positive in 76.5%, $p < 0.001$). The value-based model also reproduced the conflict-related reduction in acceptance across effort and reward levels better than the baseline (Fig. S2; RMSE 0.087 vs. 0.112).

Under the Akaike information criterion (AIC), which penalizes additional parameters less than BIC, the value-based model was best for 47, the precision model for 11 and the baseline model for 16 of 74 participants. All changes relative to BIC involved BIC baseline winners (12 moved to the value-based and 4 to the precision model). Among the 32 BIC baseline winners, the fitted conflict cost was positive in 19 (median $k_c = 0.11$), suggesting that BIC favored the baseline model partly because the conflict effect in these participants was small, not absent.

#### Stage 2: Value-Based Variants

Models in which conflict scaled the effort cost or reward sensitivity did not improve on the value-based model (mean ΔBIC vs. baseline +3.84 and −1.08; best for 2 and 5 participants; PXP 0.00 for both; BOR $< 0.001$).

| Stage | Model | k | Mean BIC | Mean ΔBIC vs. baseline (SE) | Best fit, n (%) | Expected frequency | PXP |
|---|---|---|---|---|---|---|---|
| **1** | Baseline | 3 | 432.60 | – | 32 (43.2) | 0.41 | 0.20 |
| **1** | Value-based | 4 | 418.28 | −14.33 (3.80) | 35 (47.3) | 0.51 | 0.80 |
| **1** | Precision | 4 | 429.96 | −2.65 (2.10) | 7 (9.5) | 0.08 | 0.00 |
| **2** | Baseline | 3 | 432.60 | – | 32 (43.2) | 0.42 | 0.20 |
| **2** | Value-based | 4 | 418.28 | −14.33 (3.80) | 35 (47.3) | 0.51 | 0.80 |
| **2** | Conflict × effort | 4 | 436.45 | +3.84 (0.86) | 2 (2.7) | 0.03 | 0.00 |
| **2** | Conflict × reward | 4 | 431.53 | −1.08 (1.85) | 5 (6.8) | 0.05 | 0.00 |

**Table S11.** Model comparison.

#### Recovery

We simulated data from each model using every participant’s fitted parameters and refitted all models (Table S12). The value-based and precision models were rarely confused (6% and 1% of datasets). However, conflict effects of the observed size were often attributed to the baseline model: 46% of value-based and 66% of precision datasets in stage 1, and 72–80% of interaction datasets in stage 2. When an interaction model did win, it had usually generated the data (81–83%). The low win counts for the interaction models therefore reflect limited sensitivity rather than evidence that the interactions are absent. For the same reason, participants best fit by the baseline model cannot be taken to lack a conflict effect: only 33–46% of baseline wins came from baseline-generated data.

Parameter recovery for the value-based model was good (Spearman $\rho = 0.95$–$0.99$ for all four parameters; the sign of the conflict cost was recovered in 92% of datasets).

| Stage | Generating model | Baseline | Value-based | Precision | C × effort | C × reward |
|---|---|---|---|---|---|---|
| **1** | Baseline | **0.97** | 0.01 | 0.02 | | |
| **1** | Value-based | 0.46 | **0.48** | 0.06 | | |
| **1** | Precision | 0.66 | 0.01 | **0.33** | | |
| **2** | Baseline | **0.95** | 0.01 | | 0.03 | 0.01 |
| **2** | Value-based | 0.44 | **0.53** | | 0.01 | 0.02 |
| **2** | C × effort | 0.80 | 0.01 | | **0.17** | 0.02 |
| **2** | C × reward | 0.72 | 0.04 | | 0.00 | **0.24** |

**Table S12.** Model recovery: proportion of simulated datasets best fit by each model (rows: generating model).

#### Individual Differences

The conflict cost correlated with agency loss under conflict ($\rho = 0.54$, 95% CI [0.34, 0.69]) and with the increase in state apathy ($\rho = 0.41$ [0.19, 0.59]), but not with trait apathy ($\rho = 0.12$, $p = 0.33$, $n = 70$). These associations reflected the behavioral conflict effect: the cost correlated $\rho = 0.92$ [0.86, 0.95] with the conflict-induced reduction in acceptance. Controlling for that reduction, neither association remained (partial $\rho = 0.09$, $p = 0.45$ for both).

Participants best fit by a conflict model ($n = 42$) showed larger agency loss than those best fit by the baseline model ($n = 32$; 2.48 vs. 1.28 points, $U = 937$, $p = 0.004$, $d = 0.72$), a larger increase in state apathy (0.34 vs. 0.08, $U = 474.5$, $p = 0.032$, $d = 0.58$) and a much larger conflict-induced drop in acceptance (10.1 vs. 0.4 percentage points, $U = 1113$, $p < 0.001$, $d = 1.09$), which was absent in baseline winners ($W = 206$, $p = 0.59$). They did not differ in trait apathy ($p = 0.35$). Given the recovery results, these groups may reflect the size of the behavioral conflict effect rather than qualitatively distinct responders.

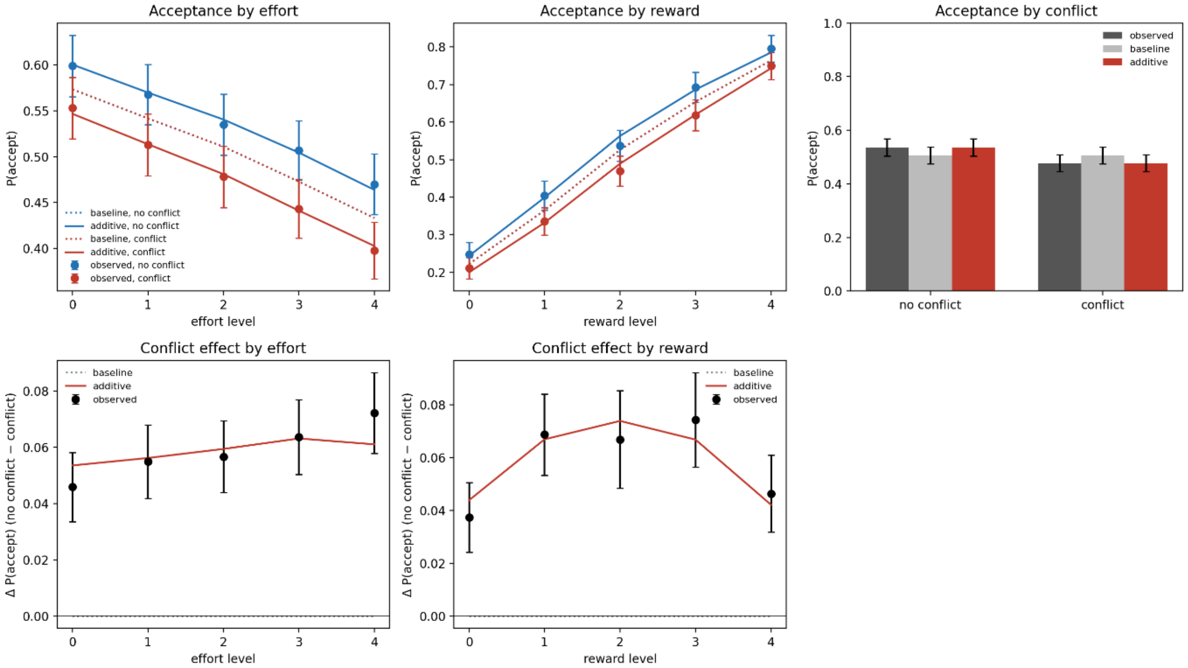


**Fig. S2.** Observed (points) and model-predicted acceptance (lines) by effort level and reward level, separately for blocks with and without conflict, for the baseline and value-based models.

### 7 Hierarchical Drift Diffusion Modeling

#### Data and Specification

We fitted hierarchical drift diffusion models to choices and decision RTs from all 81 participants, with accept as the upper boundary. Trials with RTs outside 0.15–5 s were excluded (8.4%), leaving 44,511 trials. Most excluded trials were very fast responses: 6.3% of all trials were under 150 ms, 96% of them rejections.

Effort and reward were z-scored within participant, and conflict was treatment-coded (reference: no conflict). Models used HDDM’s informative priors, a 5% outlier mixture (p_outlier = 0.05) and subject-level regression coefficients. Non-decision time was estimated but not regressed on any predictor. The starting-point intercept was estimated on the logit scale.

#### Response Times

To test whether conflict changed response times, we fitted a linear mixed model to the log-transformed RTs of the same 44,511 trials, with conflict, choice (accept vs. reject) and their interaction as predictors, effort and reward (z-scored within participant) and block as covariates, and by-participant random intercepts and slopes for conflict, choice and their interaction (lme4 with Satterthwaite degrees of freedom). Effort and reward were included because conflict changes which offers are accepted, so a choice-specific RT difference could otherwise reflect a different mix of offers. Conflict effects within each choice were estimated with emmeans (asymptotic z tests) and back-transformed to percentage changes and to milliseconds at the model-estimated RT without conflict (794 ms for rejections, 872 ms for acceptances).

The effect of conflict on RTs depended on the choice (conflict × choice: $F(1, 69.9) = 15.13$, $p < 0.001$). Rejections were faster under conflict (−7.8%, 95% CI [−11.4, −4.1]; −62 ms [−91, −33]; $z = -4.06$, $p < 0.001$), whereas acceptance RTs did not change (+0.5% [−2.3, 3.3]; +4 ms [−20, 29]; $z = 0.33$, $p = 0.74$).

#### Sampling

The reported model was sampled with three chains of 8,000 samples (burn-in 3,000, thinning 3), giving 5,001 pooled posterior samples. All group-level fixed effects, non-decision time and the starting-point intercept had R-hat ≤ 1.002. The maximum across all group nodes was 1.005, for the group SD of the conflict × effort drift term.

#### Model Comparison and Selection

Nine models were fitted to the same data (Table S13). Models M1–M7 progressively added effects of conflict on drift rate, boundary separation and starting point, and interactions between conflict and the offer attributes on drift rate. Models M8 and M9 additionally allowed effort and reward to shift the starting point. Because effort and reward were only revealed at the onset of each trial, we expected them to affect the drift rate rather than the starting point.

M8 and M9 achieved lower DIC. However, their starting-point effects ran opposite to the corresponding drift effects:

- higher reward increased drift toward acceptance but shifted the starting point toward rejection (z ~ reward = −0.033 [−0.041, −0.025]);
- higher effort decreased drift but shifted the starting point toward acceptance (z ~ effort = 0.010 [0.006, 0.014]).

This pattern indicates a trade-off between drift and starting point rather than an interpretable pre-trial bias. We therefore restricted the starting point to the block-level conflict manipulation, which participants knew before each offer. Among these models, M7 had the lowest DIC. Conflict effects on drift, boundary separation and starting point were essentially identical in M8 and M9 (Table S14), so the choice of model does not affect our conclusions.

| # | Model | Drift (v) | Boundary (a) | Starting point (z) | DIC |
|---|---|---|---|---|---|
| M1 | Offer only | R + E | – | – | 58,626 |
| M2 | Conflict boundary | R + E | C | – | 58,153 |
| M3 | Conflict drift | R + E + C | – | – | 57,498 |
| M4 | Conflict drift + boundary | R + E + C | C | – | 56,823 |
| M5 | Full conflict | R + E + C | C | C | 56,514 |
| M6 | Full conflict + C×R | R + E + C + C×R | C | C | 56,375 |
| **M7** | **Full conflict + interactions (reported)** | **R + E + C + C×R + C×E** | **C** | **C** | **56,363** |
| M8 | Offer-biased start | R + E + C | C | C + E + R | 55,671 |
| M9 | Offer-biased start + interactions | R + E + C + C×R + C×E | C | C + E + R | 55,506 |

**Table S13.** HDDM model comparison (C = conflict, E = effort, R = reward).

| Term | M7 | M8 | M9 |
|---|---|---|---|
| **v: conflict** | −0.21 [−0.39, −0.05] | −0.22 [−0.39, −0.06] | −0.22 [−0.39, −0.05] |
| **a: conflict** | −0.04 [−0.09, 0.01] | −0.05 [−0.10, 0.00] | −0.04 [−0.09, 0.02] |
| **z: conflict** | −0.014 [−0.031, 0.002] | −0.012 [−0.028, 0.003] | −0.013 [−0.028, 0.003] |
| **v: conflict × effort** | −0.031 [−0.064, 0.002] | – | −0.029 [−0.064, 0.006] |
| **v: conflict × reward** | 0.036 [−0.020, 0.097] | – | 0.040 [−0.023, 0.101] |

**Table S14.** Conflict effects across models: posterior mean [95% highest density interval (HDI)].

#### Group-Level Posteriors

In the reported model (M7), conflict reduced drift (−0.21, 95% HDI [−0.39, −0.05]). Its effects on boundary separation (−0.04 [−0.09, 0.01]) and on the starting point (−0.014 [−0.031, 0.002]) included zero, as did its interactions with effort (−0.031 [−0.064, 0.002]) and reward (0.036 [−0.020, 0.097]) on drift (Table S15).

| Parameter | Mean | 95% HDI | R-hat |
|---|---|---|---|
| v: intercept | 0.48 | [0.27, 0.70] | 1.000 |
| **v: reward** | **0.79** | **[0.64, 0.95]** | **1.000** |
| **v: effort** | **−0.21** | **[−0.28, −0.15]** | **1.000** |
| **v: conflict** | **−0.21** | **[−0.39, −0.05]** | **1.000** |
| v: conflict × reward | 0.036 | [−0.020, 0.097] | 1.000 |
| v: conflict × effort | −0.031 | [−0.064, 0.002] | 1.000 |
| a: intercept | 2.00 | [1.91, 2.11] | 1.002 |
| a: conflict | −0.041 | [−0.092, 0.012] | 1.001 |
| z: intercept (probability scale) | 0.447 | [0.421, 0.472] | 1.000 |
| z: conflict | −0.014 | [−0.031, 0.002] | 1.000 |
| t | 0.30 | [0.27, 0.34] | 1.000 |

**Table S15.** Group-level posteriors of M7; the maximum R-hat was 1.005 (group SD of v: conflict × effort).

#### Model Fit

Simulations used an Euler scheme (1 ms steps) with the standard correction for discrete boundary monitoring (Broadie et al., 1997); the simulator reproduced the analytic choice probabilities and mean decision times of the diffusion model to within 0.01 and 5 ms. Posterior predictive simulations (500 joint posterior draws, with the same RT filter applied to the simulated data) reproduced acceptance closely: observed 0.607 and 0.552 vs. predicted 0.608 and 0.556 for no conflict and conflict. Per participant, observed and predicted acceptance correlated at $r = 0.997$, and 75 of 81 participants fell within their 95% predictive interval.

Across effort levels, predictions were within 1.2 percentage points of observed acceptance (9 of 10 effort × conflict cells within the 95% interval). Across reward levels, the model slightly overpredicted acceptance at low and intermediate rewards and underpredicted it at the highest reward (deviations up to 2.5 percentage points; 2 of 10 cells within the interval). This is consistent with the curvilinear reward response in the GLMM (Table S2), which a drift rate linear in reward cannot fully capture.

RT distributions were captured well at the median (acceptances: +2 and −2 ms; rejections: +11 and +4 ms, without and with conflict). The tails were captured less well: the model underpredicted the slowest acceptances (90th percentile: −60 and −45 ms) and overpredicted the slowest rejections (+47 and +48 ms), as is typical for diffusion models without across-trial parameter variability. The model reproduced the faster rejections under conflict (median: observed −33 ms, predicted −40 ms; Table S16). The model generated almost none of the responses removed by the RT filter (0.2% of simulated vs. 8.4% of observed trials; fast rejections 0.08% vs. 6.0%). The excluded trials, most of them very fast rejections, were therefore not produced by a diffusion decision process (Fig. S3).

#### Individual Estimates

Subject-level posterior means of the conflict effect on drift correlated with agency loss ($\rho = 0.42$, $p < 0.001$), the increase in state apathy ($\rho = 0.28$, $p = 0.01$) and trait apathy ($\rho = 0.28$, $p = 0.01$, $n = 77$). Hierarchical estimation shrinks subject-level estimates toward the group mean, and the estimates of the seven near-deterministic participants rest largely on the group prior.

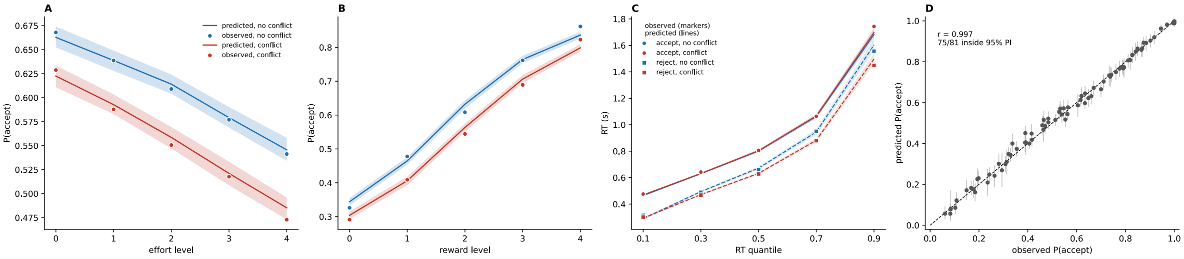


**Fig. S3.** Posterior predictive check of M7 (500 draws). **A)** Acceptance by effort level and conflict. **B)** Acceptance by reward level and conflict. **C)** RT quantiles (0.1, 0.3, 0.5, 0.7, 0.9) for accept and reject responses by conflict. **D)** Observed vs. predicted acceptance per participant. Points: observed; bars: 95% posterior predictive intervals. Simulated data were filtered with the same RT criteria (0.15–5 s) as the observed data.

| Response | Conflict | Quantile | Observed (s) | Predicted (s) [95% PI] |
| --- | --- | --- | --- | --- |
| **Accept** | No | 0.1 | 0.474* | 0.465 [0.458, 0.471] |
| **Accept** | No | 0.3 | 0.639* | 0.630 [0.623, 0.637] |
| **Accept** | No | 0.5 | 0.800 | 0.802 [0.792, 0.812] |
| **Accept** | No | 0.7 | 1.068 | 1.062 [1.048, 1.078] |
| **Accept** | No | 0.9 | 1.742* | 1.682 [1.646, 1.718] |
| **Accept** | Yes | 0.1 | 0.476* | 0.469 [0.463, 0.476] |
| **Accept** | Yes | 0.3 | 0.642* | 0.632 [0.625, 0.639] |
| **Accept** | Yes | 0.5 | 0.806 | 0.804 [0.794, 0.814] |
| **Accept** | Yes | 0.7 | 1.064 | 1.067 [1.051, 1.081] |
| **Accept** | Yes | 0.9 | 1.743* | 1.698 [1.668, 1.733] |
| **Reject** | No | 0.1 | 0.315* | 0.290 [0.282, 0.298] |
| **Reject** | No | 0.3 | 0.489 | 0.495 [0.487, 0.503] |
| **Reject** | No | 0.5 | 0.661 | 0.672 [0.661, 0.683] |
| **Reject** | No | 0.7 | 0.950 | 0.945 [0.924, 0.965] |
| **Reject** | No | 0.9 | 1.556* | 1.603 [1.559, 1.645] |
| **Reject** | Yes | 0.1 | 0.302 | 0.294 [0.286, 0.302] |
| **Reject** | Yes | 0.3 | 0.468 | 0.472 [0.465, 0.478] |
| **Reject** | Yes | 0.5 | 0.628 | 0.632 [0.622, 0.642] |
| **Reject** | Yes | 0.7 | 0.880 | 0.882 [0.866, 0.900] |
| **Reject** | Yes | 0.9 | 1.449* | 1.497 [1.460, 1.538] |

**Table S16.** Posterior predictive RT quantiles of M7 (500 draws), by response and conflict. Observed RT quantiles across all trials and participants, with the mean and 95% interval of the same quantiles in the simulated datasets (same RT filter applied). * Observed value outside the 95% predictive interval.

### 8 Supplementary Video 1.

**Agency manipulation.** This 45-second recording shows two trials of the task with the same offer: 40 points at the highest effort level (86% of thermometer height). The first trial is from a block without visuomotor conflict, and the second from a block with conflict. In both, the participant holds down the anchor keys, waits for the 3 s countdown, and then taps the ‘F’ key with the left index finger for 7 s to keep the red mercury bar inside the blue target area. The bar rises with each tap and decays at a constant rate. Without conflict, each tap raises the bar immediately. With conflict, from the sixth tap onwards each increment is delayed by an interval drawn independently for every tap (mean 500 ms, SD 100 ms, range 0–1,000 ms). This breaks the temporal link between the taps and the visual feedback.
